# Instruction Timing Governs Representational Competition in Behavioral Timescale Synaptic Plasticity

**DOI:** 10.64898/2026.11.27.769609

**Authors:** Anno C. Kurth, Toshitake Asabuki

## Abstract

Neurons can form new representations within a single experience through behavioral-timescale synaptic plasticity (BTSP), yet how such rapid learning affects previously established representations remains unclear. We present an analytically tractable theory of BTSP, constrained by experimental measurements in hippocampal CA1, to examine how successive learning events interact within individual neurons. Competition between temporally narrow potentiation and broader, weight-dependent depression generates nonmonotonic interference as a function of the separation between instructive events. Nearby events merge representations, intermediate separations produce the strongest suppression and overwriting, and distant events allow coexistence. This interference arises from the distinct timescales of potentiation and depression rather than the precise functional form of the plasticity kernel. Analytically derived synaptic-weight covariances identify the origin of this constructive-destructive interaction, and a quantitative phase diagram predicts how the transitions between regimes depend on running speed and the spatial tuning of presynaptic inputs. The theory further identifies a velocity-dependent exclusion zone in which the coexistence of distinct representations is strongly suppressed. The effects of new learning therefore depend not only on the animal’s current running speed but also on the pre-existing tuning width of presynaptic inputs. Our theory thus predicts the conditions under which new hippocampal place fields merge with, overwrite, or preserve existing representations.

## Introduction

Neural representations can be formed rapidly, sometimes after a single experience [1]. Such rapid learning raises a fundamental question: how does the formation of a new representation affect those already established in the same neuron? In hippocampal CA1, place fields can gradually drift [2, 3], undergo abrupt translocations [4], or coexist as multiple spatial representations within individual neurons [5–8]. How these distinct forms of representational dynamics can be understood through a common learning mechanism remains unclear. At the network level, inhibitory circuits can regulate competition between expressed representations through mechanisms such as lateral sharpening [9]. However, regulating neural activity does not by itself provide a direct mechanism for the interaction of induced synaptic changes with previously established weights. Does the synaptic plasticity itself implement competition directly within individual neurons, determining which representations are modified, replaced, or maintained together?

Synaptic plasticity can be described in terms of synapse-specific eligibility traces and instruction signals. In spike timing-dependent plasticity (STDP), postsynaptic spikes provide frequent, cell-local instructions coupled to short eligibility traces [10, 11], whereas three-factor learning rules incorporate modulatory signals acting on longer eligibility traces [12–14] (Figure 1 A). Although these frameworks describe how synaptic changes are induced, they are generally assumed to act only over repeated experiences. Thus, they do not explain how rapid learning is facilitated in the first place, and how previously established representations are affected by rapid learning. Behavioral timescale synaptic plasticity (BTSP) offers a way to investigate how new learning modifies previously established synaptic representations in one-shot learning. In hippocampal CA1, sparse dendritic plateau potentials act as cell-specific instruction signals, inducing large, bidirectional synaptic changes over behavioral timescales [4, 15, 16]. These changes depend on presynaptic activity, instruction timing, and pre-instruction synaptic weights. Spatially tuned CA3 inputs provide a substrate for place-field formation, while entorhinal inputs contribute to plateau potential generation [17, 18]. Related forms of BTSP-like plasticity have also been observed in hippocampal CA3 and the neocortex [19–21]. By combining sparse, cell-local instruction signals, long eligibility traces, and substantial single-trial weight changes, BTSP occupies a distinct position among synaptic learning mechanisms (Figure 1 A). Importantly, its strong weight-dependent plasticity raises the possibility that competition between neural representations emerges directly in individual cells.

**Figure 1:**
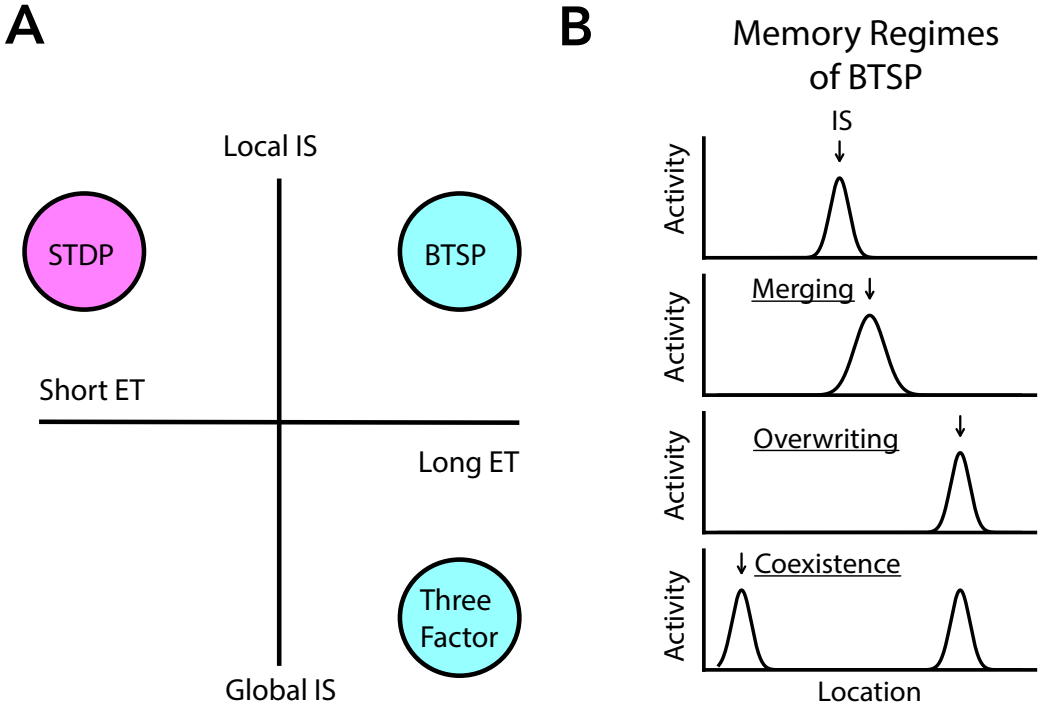
Synaptic changes operating on neural representations. **A** Taxonomy of stylized models of synaptic plasticity. Models are differentiated based on whether instruction signals are cell-specific (local) or whether multiple cells are affected (global), and whether the synapse-local eligibility traces are short (on the order of milliseconds) or long (on the order of seconds). Pink indicates frequent while turquoise rare instruction signals. **B** Three idealized memory regimes for BTSP-like plasticity acting on weights of previously established representations via bidirectionally changing synaptic weights, for example of CA1 place fields. Arrows indicate instruction signal triggering synaptic changes.

The timing and regulation of instruction signals have emerged as important determinants of BTSP-mediated learning. Previous studies have explored how instruction signals support weight consolidation [22], memory formation [23], how entorhinal inputs may provide target signals for learning [18], and how inhibitory circuits regulate plateau potential generation [24, 25]. Building on the formalism of Li and Roxin [26] which they used to study attractor formation and memory capacity in recurrent CA3-like networks, we address how instruction timing governs competition between newly formed and previously established representations in a model of BTSP-like plasticity constrained by experimental measurements [4]. We analytically show that competition between narrow potentiation and broader weight-dependent depression generates a characteristic constructive-destructive covariance structure. This competition gives rise to three memory regimes: nearby instruction signals cause representations to merge, intermediate separations lead to overwriting, and sufficiently distant signals allow representations to coexist (Figure 1 B). The destructive interactions define an exclusion zone in representational space that constrains the density of representations maintained within individual neurons. We further derive how the location, extent, and strength of this zone depend on the time scales of plasticity and the velocity at which representational space is traversed. Finally, we show how the statistics of successive instruction signals determine whether this competition manifests as gradual representational drift, abrupt relocation, or coexistence of multiple fields. These findings depend on the shape but not the concrete choice of the plasticity kernel. Together, our results establish a common theoretical framework linking distinct forms of representational dynamics to a shared mechanism of synaptic competition for the plasticity underlying rapid learning, and unifies key properties of BTSP-like plasticity with the statistics of CA1 representations.

## Results

### Model and Analytical Framework

We study the weight dynamics of feedforward connections onto a single neuron with a minimal model of BTSP-like plasticity inspired by Li and Roxin [26].

Our model is motivated by feedforward CA3-to-CA1 connections and the contribution of EC3 inputs to plateau potential generation. Although these features motivate our model choices, the framework can also apply to BTSP-like plasticity in other representational spaces (see the Discussion).

We assume an agent that runs along a circular track of length *L* with a constant velocity *v* (Figure 2 A). The postsynaptic neuron receives feedforward input from *N* presynaptic neurons whose place-field centers are equally spaced along the track. Each presynaptic neuron has a unit-peak Gaussian spatial response with width *σ*_input_(*v*) that scales linearly with running speed leading to a constant temporal width independent of *v* [19]. We denote the center of each presynaptic place field by *x* and its time of peak firing by *t*_*x*_. Because we assume the running speed to be constant, spatial position and time are linearly related, allowing us to use either representation interchangeably.

**Figure 2:**
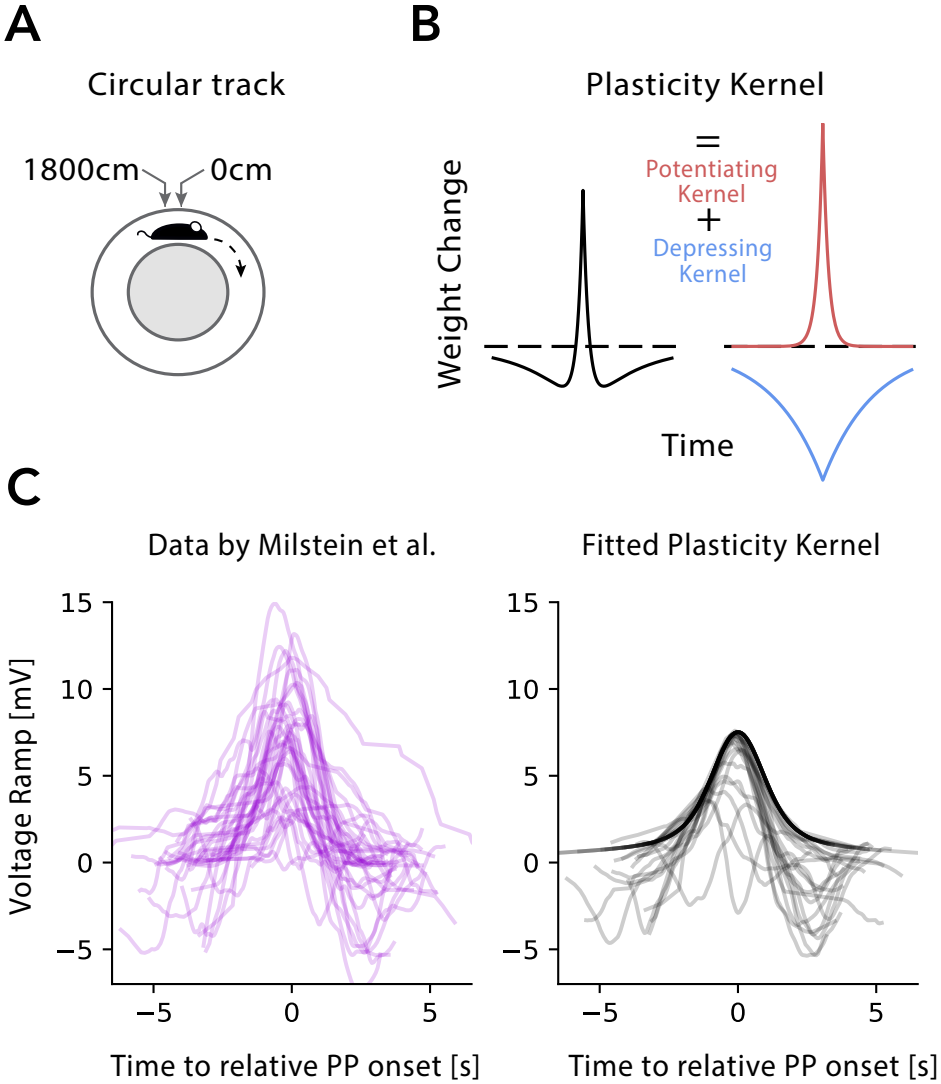
Experimental Setup and Plasticity Kernel. **A** Experimental setup: An agent is running around a circular track of length 1800 cm and receives spatially structured input representing the track. **B** The BTSP-like plasticity kernel is the sum of a potentiating and a weight-dependent depressing kernel. **C** Experimental data by Milstein et al. [4] capturing weight-dependent bidirectional plasticity (left) and fit based on Equation 2 (right).

Assuming sparse instruction signals (at most one per lap) and synaptic updates to occur only after one lap is completed, the weight change at the synapse with pre-synaptic place field center *x* can be written as

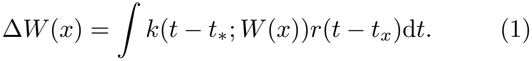

Here, *k* denotes a plasticity kernel that depends on the timing of the instruction signal (for BTSP: onset of a plateau potential) at time *t*_*∗*_ and the initial weight *W* before the synaptic change. *r*(*t*) denotes the generic pre-synaptic input activity. The integration is understood to be over the time required to complete one lap. We assume periodic boundary condition for the involved functions. The update rule then takes the form *W* ← *W* +*ϵ*Δ*W*. Here *ϵ* is the learning rate that additionally to the instruction timing and the pre-instruction weight controls the size of the weight update.

For BTSP, experimental data suggests that, depending on the initial weight and the pre-synaptic activity relative to instruction signal, synapses can be potentiated or depressed [4]. We incorporate this via a plasticity kernel of the form (see also [26], Figure 2 B)

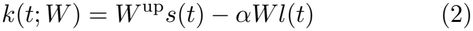

where

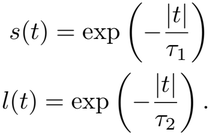

Here, *W* ^up^ is a variable controlling the upper weight limit, *τ*_1_ *< τ*_2_ are time-constants defining the width of the potentiating and depressing plasticity windows, and *α* controls the strength of the depression. For the numerical results, we use values for *τ*_1_, *τ*_2_ and *α* that are obtained by fitting the model to the experimental data from Milstein et al. [4] who quantified the dependence of BTSP-induced changes on the instruction timing and pre-plasticity response (see Section S1.1, Figure 2 C). A sloppiness analysis and bootstrapping reveals that while that data constrain the values of *τ*_1_ and *α* reasonably well, the value of *τ*_2_ can only be bounded from below (Figure S1, Figure S2). This is due to the track length used in the recordings by Milstein et al. [4]. The values of *τ*_1_, *τ*_2_ and *α* used in the remainder of the study are taken from the optimal fit to the full data set, where *τ*_2_ attains a physiologically sensible value. Additionally, *τ*_2_ is varied within physiological bounds to show robustness of the results. The model parameters used in the analyses and simulations are summarized in Table S2. Note that Milstein et al. [4] argue that the BTSP kernel is asymmetric (see also [3, 15]), with past-events being able to induce synaptic changes from events farther in the past. Although the BTSP kernel measured in CA1 is temporally asymmetric [4], we use a symmetric kernel here. We discuss the implications of this simplification for our predictions in the Discussion.

In the following, we use

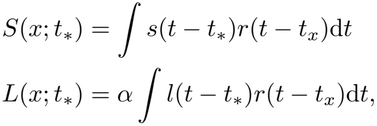

and similarly *S*^*n*^(*x*) for 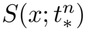 where 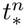 denotes the onset of the *n*-th plateau potential, and *mutatis mutandis* for *L*^*n*^. *S*(*x*) and *L*(*x*) thus measure the overlap of the kernel functions *s* and *l* that are centered around the instruction signal timing with the input *r* that is centered around when the place field center of the pre-synaptic cell is traversed. Writing *W* for the feedforward weight vector (*W* (*x*))_*x*_, and using a similar abbreviation for other variables depending on *x*, the weight after the *n* + 1−st plateau potential takes the form of an affine recurrence relation:

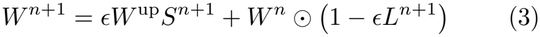

Here ⊙ denotes the Hadamard product.

Unrolling Equation 3 in time leads to

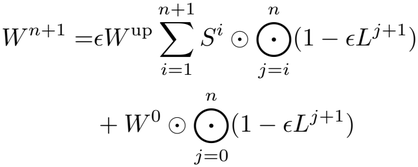

where the empty product equals the 1-vector, and *W* ^0^ denotes the initial weights. This representation makes explicit that, provided |1 − *ϵL*^*k*^(*x*)| *<* 1, contributions of past weights are suppressed exponentially fast with the speed of the decay depending on the learning rate and *L*^*k*^(*x*).

For Equation 3 to make sense physiologically, two requirements must be satisfied: the synaptic weights are not allowed to grow without bounds, and they are not allowed to change sign. We impose this by setting an appropriate learning rate (see Section S1.3 for the derivation of the corresponding bound on *ϵ*).

Assuming additionally that (*S*^*n*+1^, *L*^*n*+1^) are independent and identically distributed (i.i.d) for all *n*, and independent of *W* ^*n*^, Equation 3 has a stationary solution *W* that satisfies

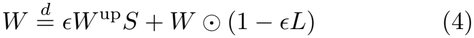

in distribution where (*S, L*) ~ (*S*^*n*+1^, *L*^*n*+1^) is independent of *W*. In general, the stationary distribution depends on the initial weights *W* ^0^, but we omit this explicit dependence in the notation. See Section S1.4 for a brief discussion of the convergence of the recurrence relation.

In summary, these equations describe how dendritic plateau potentials alter the synaptic inputs underlying a neuron’s spatial response. Inputs active close in time to a plateau are preferentially strengthened, whereas broader, weight-dependent depression can weaken synapses supporting previously established place fields. Thus, a new learning event may modify an existing representation rather than simply create another one. By tracking how these changes accumulate across repeated learning events, the model provides a framework for analyzing synaptic weight stability and determining whether newly learned representations merge with, overwrite, or coexist with earlier ones.

### Precise Instruction Timing Reduces Synaptic Weight Variability

Based on the Equation 4, the mean of the stationary weight distribution can be readily determined (see also Li and Roxin [26] equation 15 ff.) as

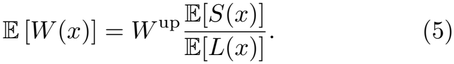

The stationary mean thus depends on the relative expected overlap between the kernels controlling potentiation and depression and the input, and is independent of the learning rate.

Writing Δ(*x*) = (*S*(*x*) − *L*(*x*)E[*S*(*x*)]*/*E[*L*(*x*)] for the fluctuations of the potentiating overlap relative to a rescaled depressive overlap, the weight covariance function is given by

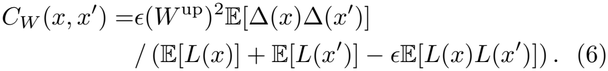

Given the assumption on the learning rate, the denominator of the covariance is always positive if E[*L*(*y*)] *>* 0 for at least one *y* = *x, x*′. For the remaining cases we set the covariance to 0. In contrast to the mean, the covariance scales with the size of the learning rate (Figure S3 A, B). See Section S1.5 for the corresponding derivations.

Weights that undergo frequent synaptic changes converge to the stationary state exponentially fast:

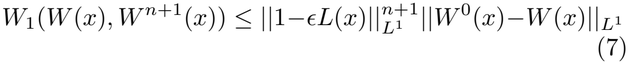

Here *W*_1_ denotes first Wasserstein distance (see Section S1.6). Weights that only rarely undergo changes or whose changes are modest (and thus play a less important role for the expression of representations) might thus need a long time to converge. As is the case for the covariance, the speed of convergence is directly controlled by the learning rate.

Jointly, Equation 6 and Equation 7 show a classical “adaptability-accuracy tradeoff” [27], where a speed up in convergence comes at the cost of an increase in weight variability (Figure S3 C, D). For BTSP-like plasticity the situation is clear: since synapses undergo rapid changes in single trials, synaptic weights are in principle prone to large fluctuations. Repeated plasticity events triggered by consecutive instruction signals can thus induce fluctuations in the expression of learned representation, which in turn introduces noise to the readout. This can be counteracted by precise control of the instruction signal. Precise instruction timing can therefore stabilize rapidly learned synaptic weights by reducing their variability (Figure S3 D). Having established how instruction timing controls the stability of individual weights, we next examine how the same plasticity mechanism governs competition between different representations.

### Synaptic Competition Generates Positive and Negative Weight Correlations

To study the interplay between synaptic competition and instruction timing, we conduct a more careful analysis of the weight covariance function *C*_*W*_. First, we assume that instruction timings are uniformly distributed during track traversal. This implies that the weight covariance function and thus especially its numerator is stationary:

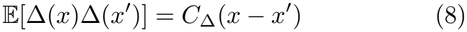

Assuming that the input place fields are sufficiently dense, E[Δ(*x*)] = 0 implies

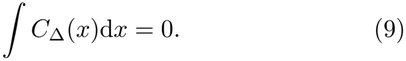

where we integrate over the track (see Section S1.7). Noting that the denominator of *C*_*W*_ is always positive, we conclude that the sign of *C*_*W*_ and *C*_Δ_ coincide, allowing us to draw some fundamental conclusions about the shape of *C*_*W*_. Since *C*_Δ_(0) *>* 0, and *C*_Δ_(*x*^far^) ≈ 0 for a 0 *<< x*^far^, the vanishing integral implies that at intermediate distances *C*_Δ_(*x*^inter^) must become negative. We thus expect the weight covariance to resemble a Mexican hat-like profile. We note that this property is a direct consequence of Equation 9 which does not depend on a concrete choice of plasticity kernel, as long as E[Δ(*x*)] = 0 and the narrow potentiation dominates the wide suppression around instruction onset.

Simulations confirm this general structure with a peak at 0, followed by a negative trough and approximately zero covariances for large distances (Figure 3 A, B).

For a more fine grained analysis, we calculate the weight covariance under the assumption that instructions only happen at *t*_*x*_ and *t*_*x*′_ while systematically moving *x*′ away from *x*. In this case, the numerator admits a closed form expression (see Section S1.8):

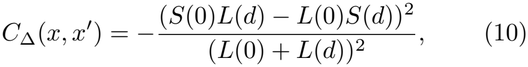

and similarly for the weight covariance *C*_*W*_ (*d*). Here *d* denotes the difference *t*_*x*_ − *t*_*x*′_. For the chosen instruction timings the covariance is always negative unless *x* = *x*′, in which case it is zero. This is expected because here the comparison is between optimally and non-optimally timed instruction signals, and after convergence *any* non-optimally timed instruction signal is at worst destructive or at best indifferent. Equation 10 shows that the distance dependence is controlled by a direct competition of the potentiation and depressing kernels integrated against the inputs: for short distances both behave similarly, thus approximately canceling each other. At large distances, both tend to zero. For intermediate distances, the longer time-scale of the depressing kernel makes it more susceptible for distant inputs and thus leads to a decorrelation. Simulations confirm the closed form expression for *C*_*W*_ (Figure 3 C). Relaxing the above restrictive assumption on instruction signal location, we perform similar simulations where instruction timings are drawn from a two-component Gaussian mixture with standard deviation *σ*_IS_ and means *t*_*x*_, *t*_*x*′_ (Figure 3 D). In this case, the covariance is positive for small distance due to constructive contribution of close-by instructions. However, the covariance generally follows the same shape with a similarly located minimum at intermediate distances and a limit of 0 for large differences.

**Figure 3:**
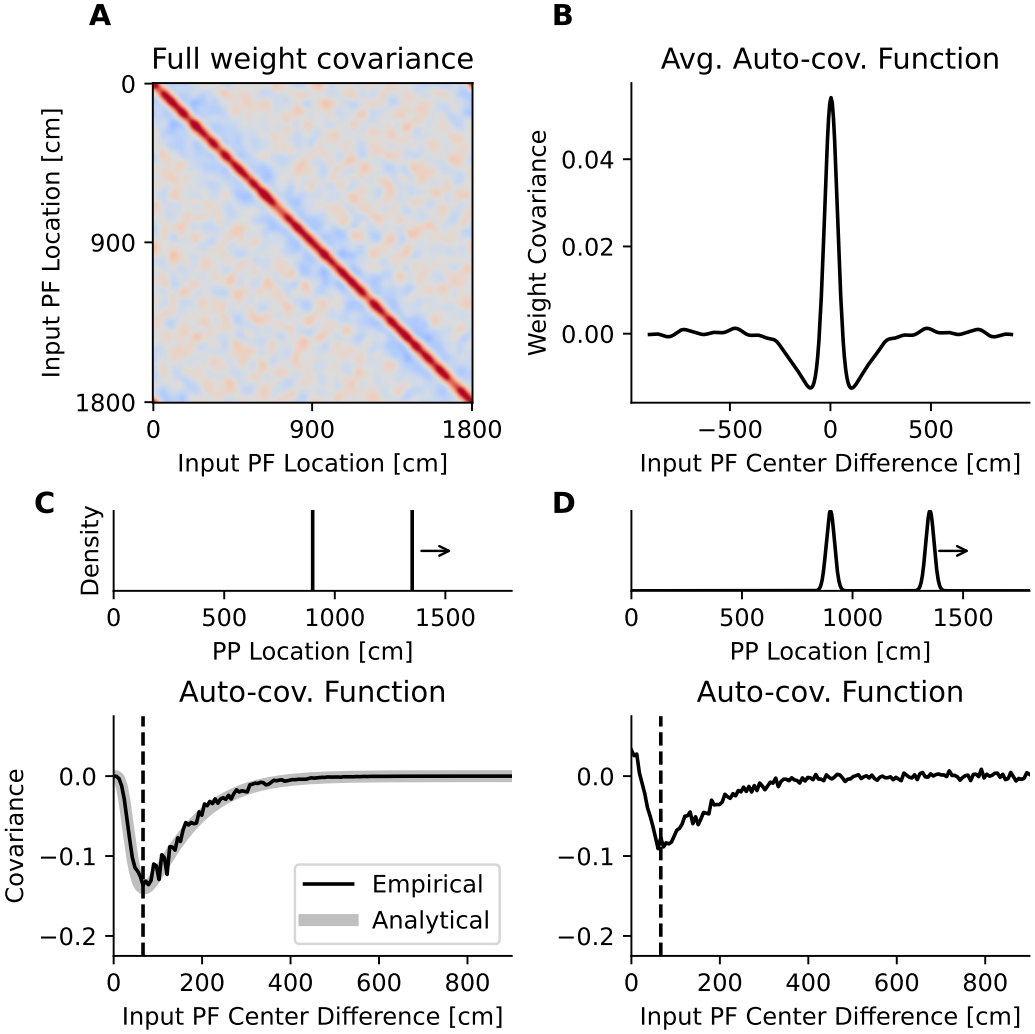
Constructive-Destructive Structure for Weight Covariances. **A** Raw weight covariances for uniformly distributed instruction signals. **B** Mean weight covariance function averaged over individual weight covariances. **C** Top: Schematic of instruction timing distribution. Instruction signals are drawn from the sum of two Dirac distribution at different values. Arrows indicate direction of movement. Bottom: Covariance function for positive differences. Vertical dashed line indicates the minimum of the analytically determined covariance function. For the empirical curve, we averaged over 5 independent realizations of the weight evolution. **D** As in **C**. Instruction signals are now drawn from a Gaussian mixture model with two components and standard deviation of *σ*_IS_ = 750 ms. Vertical dashed line as in **C**.

### Instruction Signal Separation Controls Merging, Overwriting, and Coexistence

What are the consequences of this constructive-destructive covariance structure for the interaction between neural representations? The competition between potentiation and weight-dependent depression suggests three distinct memory regimes determined by the separation between successive instruction signals. At short separations, overlapping potentiation promotes the merging or broadening of representations. At intermediate separations, depression dominates the interaction and weakens previously established representations, leading to overwriting. At large separations, synaptic interactions diminish, allowing distinct representations to coexist.

We next examined whether these regimes occur during rapid learning for idealized and noisy instruction signals (Figure 4 A). Simulations show that nearby instruction signals produce merged representations (Figure 4 B, difference of means of 12.5 cm). At intermediate separations, successive instructions weaken previously established representations and can eventually erase them through repeated learning (Figure 4 C, difference of means of 125 cm). In contrast, sufficiently distant instructions preserve existing representations, allowing multiple representations to coexist (Figure 4 D, difference of means of 437.5 cm).

**Figure 4:**
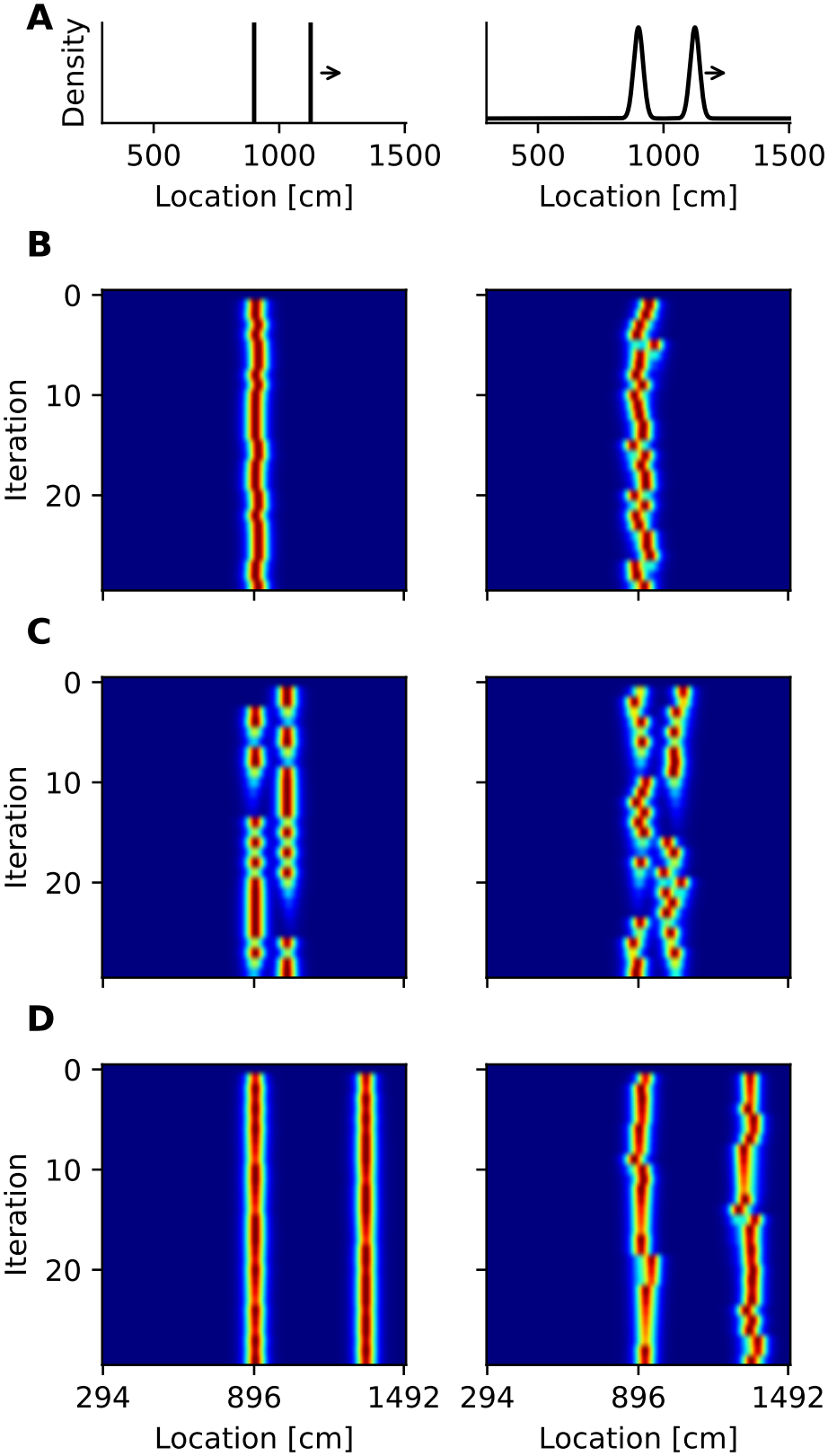
Three Memory Regimes of BTSP-like Plasticity. Weight evolution is tracked over 30 iterations. **A** Schematics of the distribution from which instruction signals are drawn. **B** Due to the high proximity of the instruction signals, representation are merged into one larger representation. **C** For intermediate distances, individual instruction signals overwrite the other representation. **D** For large distances, different instruction signals spare the other representation, leading to their coexistence. Parameters as for Figure 3 **C, D**.

Thus, bidirectional BTSP-like plasticity generates an intrinsic form of synaptic competition that selectively suppresses existing representations over a characteristic range of separations. We refer to this range as exclusion zone, which constrains the coexistence of distinct representations within individual neurons. Its existence is consistent with the findings of Milstein et al. [4] who refer to the complete overwriting of representation as “translocation”.

### Running Speed Transforms the Exclusion Zone

What determines the location of the exclusion zone? It depends on the time constants of the potentiation and depression, *τ*_1_ and *τ*_2_, as well as the velocity *v* which controls the width of the input place field *σ*_input_(*v*). To systematically investigate the relationship between these quantities and the exclusion zone, we first study the center of the zone defined as the minimum of the covariance function *d*^*∗*^ (Equation 10).

First, we fix the velocity *v* and investigate the location of *d*^*∗*^ as a function of the relationship between *τ*_1_ and *τ*_2_. We introduce *γ* ∈ (0, 1) and define *τ*_1_ = *γτ*_2_. As *γ* → 1 *d*^*∗*^ becomes ill-defined. Systematically varying *γ* shows that, as expected, *d*^*∗*^ grows with *γ* (Figure 5A). At the same time, the location defining minimum attains a maximally negative value for *γ* ≈ 0.2. Differentially varying *γ* and *v* shows that the variables are commensurable for the center of the exclusion zone (Figure 5 B), especially implying that it grows with increasing velocity.

**Figure 5:**
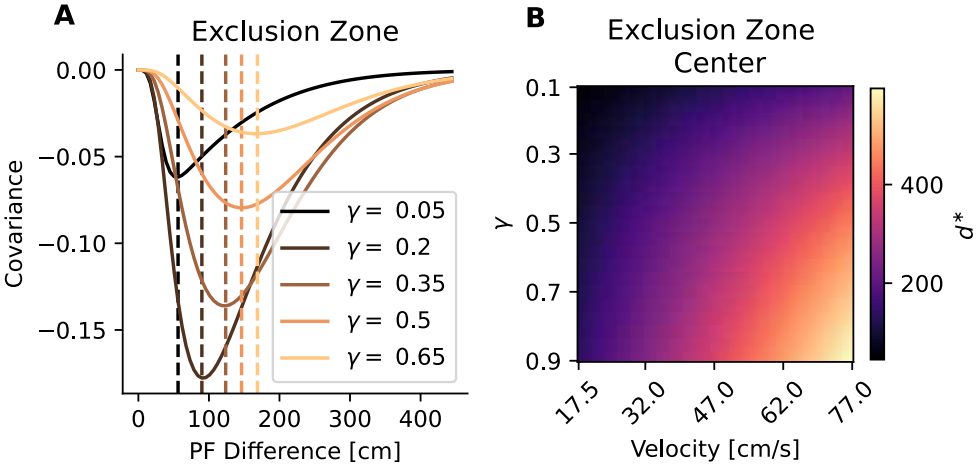
Plasticity Timescales and Running Speed Shift the Exclusion Zone. **A** Covariance and exclusion zone (quantified by the minimum of the covariance) as a function of *γ* = *τ*_1_*/τ*_2_. Vertical lines indicate *d*^*∗*^. The velocity is 25 cm s^*−*1^. **B** Center of exclusion zone as a function of *γ* and *v*.

Where are the boundaries of the exclusion zone? Where do the transitions between the memory regimes occur? To address this, we study min{*W* (*x*), *W* (*x*′)} as a function of *d*. In the stationary limit of instruction signals occurring either at *t*_*x*_ or *t*_*x*′_ the expected minimum can be approximated by

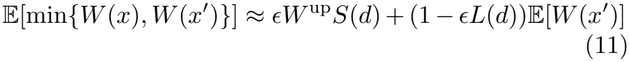

(see Section S1.9). Simulations confirm that this approximation describes the dependence of the expected minimum on *d* well for the physiologically relevant velocities (see Figure S4), and thus can be used to determine the boundaries of the exclusion zone. We operationally define the overwriting regime as the range of separations for which E[min{*W* (*x*), *W* (*x*′)}] ≤ *χ* · E[*W* (*x*)|*d* = 0] with *χ* = 0.6. Additionally, we study the domain defined by *χ* = 0.3. The first criterion allows us to construct a phase diagram in the distance-velocity plane, distinguishing merging, overwriting, and coexistence (Figure 6). We find that both the domain of largest suppression (*χ* = 0.3) and the overwriting regime in general (*χ* = 0.6) scale with velocity. This first domain we define as the exclusion zone. To account for the uncertainty in the estimate of *τ*_2_ we consider equivalent phase diagrams for different values of *τ*_2_. Increasing *τ*_2_ leads to an enlargement of the overwriting region and the exclusion zone, while their onset does not meaningfully change (Figure S5).

**Figure 6:**
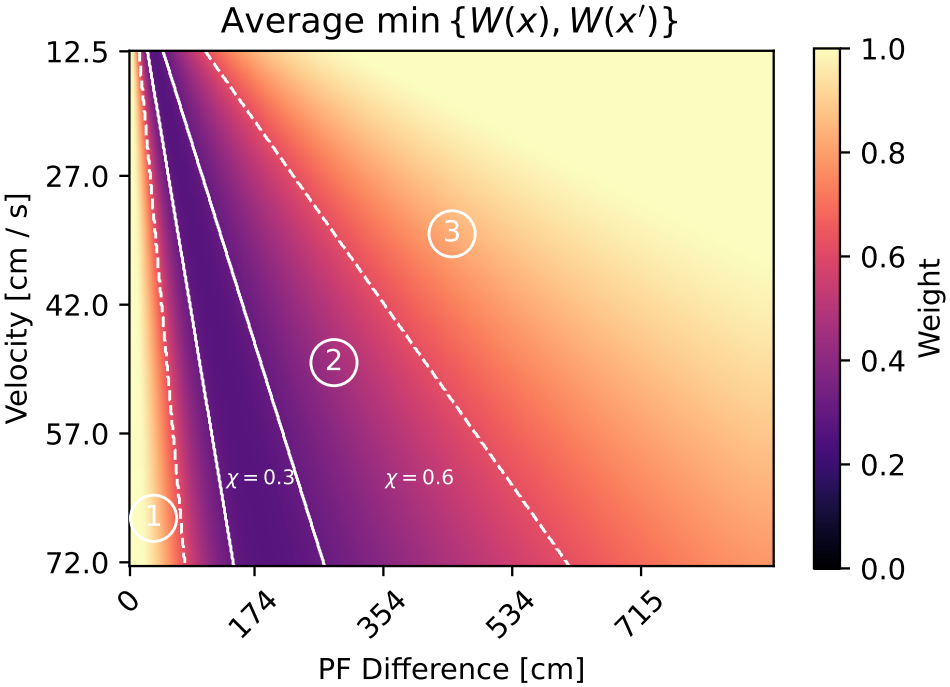
Phase diagram of merging, overwriting, and coexistence. The three memory regimes depend on running speed and the separation between instruction signals: 1, merging; 2, overwriting; and 3, coexistence. Level-set enclose areas of phase space for which E[min*{W* (*x*), *W* (*x*′)*}*] *≤ χ ·* E[*W* (*x*)|*d* = 0]. The area enclosed by the solid line defines the exclusion zone (*χ* = 0.3). The dashed line encompasses the overwriting memory regime (*χ* = 0.6) that includes both strong weight suppression of previous representations as well as partial overwriting.

Up to this point, we assumed that the spatial place field width scaled linearly with the velocity, leading to the temporal place field width of the input cells being constant. This assumption is approximately correct if the same environment is always traversed with similar velocity: Li et al. [19] showed that CA3 place fields formed with BTSP-like plasticity grow linearly with velocity (compare also the place field size in CA1 [15]), leading to highly similar activity time. Even if the velocity changes over time (for example after familiarization), a systematic change in the traversal velocity can in principle dynamically resize the CA3 place fields through repeated BTSP events. However, since BTSP-like plasticity acts on single trials, this leaves open the question how the different memory regimes behave when the velocity controlling the size the CA3 place field differs from the velocity during trials in which CA1 neurons have an instruction event.

To investigate this, we fix a reference velocity *v*_ref_ that determines the size of the input place field while varying the traversal velocity of the agent. The reference velocity fundamentally limits the size of the exclusion zone (Figure 7 A). At high velocities (relative to the reference velocity) strong suppression of previous representation gradually gives way to a softer overwriting. Varying the reference velocity shows that the larger the reference velocity the larger width of the exclusion zone (Figure 7 B). This can be understood in context of the also larger input place fields for higher reference velocity, that effect the depressing part of the plasticity kernel also from farther away parts of the representational space. Note that the upper end of the exclusion zone is, for fixed learning rate and plasticity time-constants, only dependent on the reference velocity. The onset of the exclusion zone is largely independent of reference velocity at low traversal speeds and increases approximately linearly with traversal velocity until approaching the upper boundary of the zone. Additional phase diagrams illustrate the effects of reference velocity (Figure S6) and *τ*_2_ at a fixed reference velocity (Figure S7).

**Figure 7:**
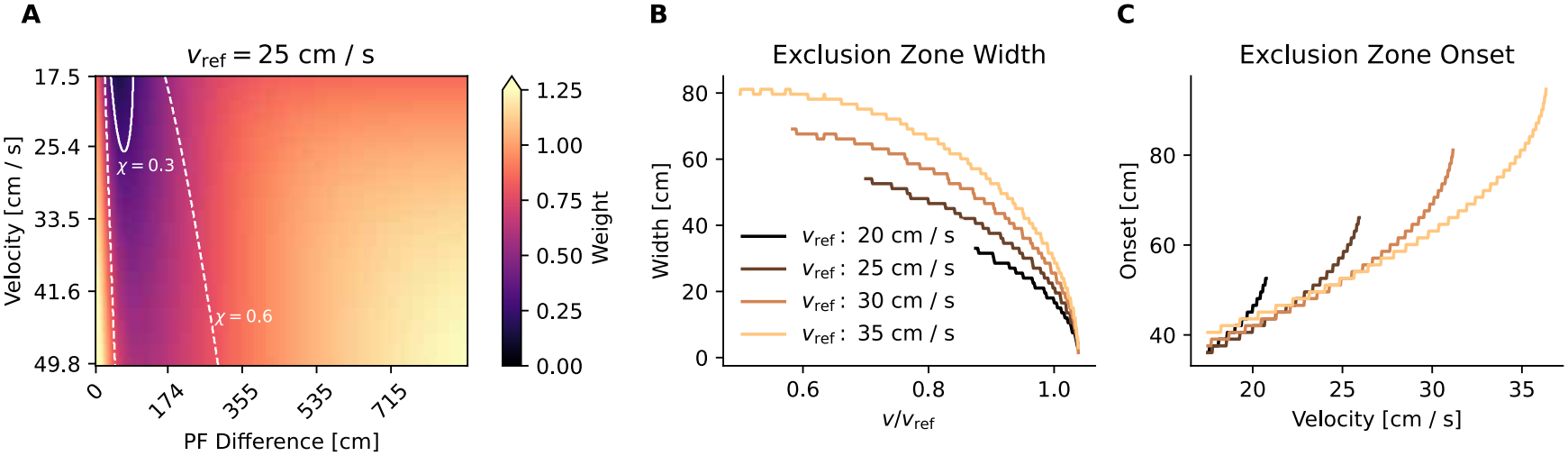
Memory regimes for varying reference and traversal velocity. **A** Phase diagram as in Figure 6 for fixed reference velocity of 25 cm s^*−*1^ that effectively rescales the input place field size at velocity *v* according to *v*_ref_ */v*. **B** Exclusion zone width as a function of the velocity relative to the reference velocity, *v/v*_ref_. **C** Exclusion zone onset as a function of velocity *v*. Results here used *ϵ* = 1.05.

Taken together, the constructive-destructive covariance pattern and the large learning rate characteristic for BTSP-like plasticity separate the phase space spanned by representational space and its traversing velocity into three domains that correspond to three distinct memory regimes. Our theory predicts a learning-rate dependent exclusion zone in which, for sufficiently large learning rates, subsequent inductions strongly suppress previously learned representations if the traversing velocity is similar across trials (including the trials in which CA3 input representations are formed or updated). This strongly echoes the velocity-dependence of place field sizes, a hallmark property of BTSP in CA1 pyramidal cells [17]. If the traversing velocity is much higher than the velocity that defined the input place field size, the strong weight suppression gives way to a softer partial overwriting.

## Discussion

Behavioral timescale synaptic plasticity (BTSP) enables rapid changes in hippocampal spatial representations [4, 15, 16] (see Magee [28] for a recent review), although other calcium-dependent mechanisms can also contribute to place-field formation [29]. Yet these changes are not limited to the formation of new place fields. CA1 representations can undergo gradual shifts [2, 3], abrupt translocations [4], or coexist as multiple place fields within individual neurons [5–8]. Our results identify a common synaptic principle governing these distinct forms of representational change. We show that the relative timing of successive instruction signals determines whether new learning merges with, overwrites, or preserves previously established representations. Thus, a single BTSP-like plasticity rule provides a unified framework for understanding how the temporal organization of learning shapes representational dynamics.

### Three Memory Regimes for BTSP-like Plasticity

The mechanism underlying these three regimes is competition between potentiation and weight-dependent depression operating over different timescales. Because depression scales with existing synaptic strength, the effect of a new learning event depends on what has already been learned. This creates an intrinsic form of competition between representations within a single neuron, without requiring inhibition-mediated competition between neurons. Our analytical results show that this mechanism generates a characteristic constructive-destructive structure in synaptic weight covariances (Figure 3). At short separations, successive instruction signals promote the merging or broadening of representations. At intermediate separations, depression dominates, allowing new learning to weaken or overwrite previously established representations. At large separations, synaptic interactions diminish, permitting multiple representations to coexist. The destructive regime defines an exclusion zone that constrains how closely distinct representations can be maintained within individual neurons. Thus, the same synaptic plasticity mechanism supports rapid representational learning while regulating the coexistence of previously learned representations (Figure 4).

### Overwriting Depends on Velocity

A central prediction of our theory is that the spatial organization of representational competition depends on the velocity at which representational space is traversed. Because the potentiating and depressing components of BTSP operate over distinct temporal windows, increasing traversal speed shifts their interactions toward larger spatial separations. Consequently, both the merging regime and the exclusion zone expand with running speed (Figure 6). This is consistent with the known velocity dependence of BTSP-induced place-field widths [15], but also predicts a distinct effect on interference between successive learning events. For the model parameters used here, pronounced overwriting is predicted at spatial separations of approximately 0.4 m to 1.5 m for running speeds from 20 cm s^*−*1^ to 40 cm s^*−*1^. Critically, we identify the reference velocity controlling the size of input place fields as a variable that constraints the location of the exclusion zone in given individual trials (Figure 7). The predictions of the theory can be tested experimentally by measuring how newly induced plateau potentials affect previously established place fields as a function of their spatial separation and the animal’s running speed. Artificially altering the load of treadmills provides an ideal additional control variable to isolate the effects described here.

Previous studies have characterized the statistical organization of CA1 place fields in large environments. Rich et al. [6] reported that place-field locations within individual neurons are approximately consistent with a Poisson process, while the propensity to express place fields varies substantially across neurons and follows a Gamma distribution. Lee et al. [30] further showed that this propensity is stable across time and contexts but changes with reward and environment. These observations raise the question of how synaptic competition shapes the spatial organization of place fields. Our analysis predicts that successive BTSP events suppress previously established representations most strongly at intermediate separations and low to intermediate velocities. If multiple place fields are formed and updated predominantly through this mechanism, their spacing should exhibit a depletion at these separations relative to an independent Poisson process matched for field propensity. The depleted range is predicted to initially grow with increasing running speed before turning into a general suppression, providing a direct experimental test in sufficiently large environments.

### Limitations

Our analysis isolates synaptic competition in a single-neuron model of BTSP-like plasticity, using parameters constrained by experimental measurements in hippocampal CA1 [4]. The central mechanism depends on potentiation and weight-dependent depression operating over different timescales, rather than on the precise functional form of the plasticity kernel. For computational convenience we used symmetric plasticity windows, constant traversal velocity, and sparse instruction signals. Experimentally measured CA1 plasticity is temporally asymmetric, and the longer depression timescale is not tightly constrained by the available data. These factors may affect the quantitative boundaries of the exclusion zone, but not its qualitative appearance.

The analytical derivation on which the analysis builds on assumes that successive instruction signals occur independently. However, neural representations can undergo gradual changes in their spatial locations [2, 3], and BTSP can modify or reinstate previously established place fields [31]. Such observations indicate correlations between successive instruction signals influence representational dynamics. If consecutive instruction events are correlated, the formalism developed above cannot be readily applied. However, if consecutive instructions occur at random and i.i.d. *differences* from the previous one considering a moving coordinate system for the weights allows for a theoretical treatment. In Section S1.10 we perform the corresponding analysis and show how the analyses above inform the case of systematically biased instruction signals and allow covering representational drift in this framework.

Similarly, our analysis specifies how given instruction signals modify existing representations, but does not determine when those signals are generated. The regulation of instruction timing by circuit or single neuron dynamics therefore provides a complementary mechanism for controlling which representational regime is expressed [24, 25, 32].

### Generality of Findings

The transition between the memory regimes depends not only on reference and traversal velocity, but also on the time-scales of potentiation and depression. While *τ*_1_ can be constrained reasonably well, the fitting procedure yields only a bound for *τ*_2_. Varying the value of *τ*_2_ reveals qualitatively similar behavior while quantitatively expanding the overwriting regime while leaving its onset at similar locations.

The input model considered here is inspired by CA3 place fields providing feedforward drive to CA1 via Schaffer collaterals. The activity of the input neurons varies smoothly while traversing the one-dimensional representational space. Each input neuron has only one place field (compare Maimon et al. [8]). In cortical networks, these assumptions are no longer valid. There, subsequent representations cannot generally be assumed to follow smooth trajectories in a one-dimensional representational space. Additionally, input neurons generally express many representations. In the case of uniformly distributed instruction events the numerator of the covariance between weights of input neuron *i* and *j* can be expressed as

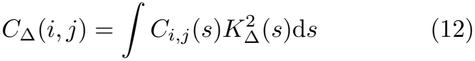

where 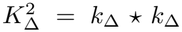 is the correlation function and *C*_*i,j*_(*s*) = E[*r*_*i*_(*t*)*r*_*j*_(*t* + *s*)] is the stationary raw correlation function of the neurons *i* and *j* activity (see Section S1.11). One can again show that 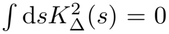 and, given the shape of *k*_Δ_,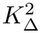 is approximately Mexican-hat shaped (Figure S9). Thus, arguing as above, the temporal correlation structure of presynaptic activity is transformed by the effective plasticity kernel into structured synaptic weight covariances. This extends the principle of BTSP-mediated synaptic competition discussed here beyond spatially organized hippocampal inputs. In cortical circuits, the resulting interactions between representations will depend on the temporal correlations among presynaptic inputs and need not follow the same one-dimensional spatial organization considered here. Concretely, if the time-scales of cortical BTSP-like plasticity are similar to CA1 BTSP our analysis predicts that weight suppression is strongest, provided a suitably timed instruction signal, between weights from pre-synaptic neurons that partake in representations that are separated by approximately 2 s to 4 s.

### Outlook

Taken together, our findings identify instruction timing as a key determinant of how new learning interacts with existing neural representations. This framework complements recent work emphasizing the role of instructive signals in BTSP-mediated learning [33] and mechanisms such as spike-history gating that regulate plateau potential generation [32]. By distinguishing the regulation of instruction signals from their synaptic consequences, our theory provides a basis for understanding how circuit-level learning signals shape the organization and stability of neural representations.

## Data Availability

The neural recordings from Milstein et al. [4] are available on GitHub (https://github.com/neurosutras/BTSP). The synthetic data used in this study can be reproduced with the source code.

## Code Availability

The complete source code used for the numerical simulations and data analyses will be released publicly upon publication.

## Author Contributions

ACK and TA conceived the study and wrote the paper. ACK performed the derivations, simulations and data analyses.

## Competing Interest Statement

The authors declare no competing interests.

### Acknowledgments

This work was supported by RIKEN Center for Brain Science (TA) and RIKEN Cluster for Pioneering Research (TA).

## Materials and Methods

We modeled the evolution of feedforward synaptic weights onto a single neuron receiving *N* = 300 Gaussian spatial inputs with equally spaced place-field centers along a circular track of length *L* = 1800 cm according to Equation 3. Unless otherwise specified, the traversal velocity was *v* = 25 cm s^*−*1^ and the spatial width of presynaptic place field width was *σ*_*x*_ =15 cm at *v*_0_ =22.5 cm s^*−*1^ (compare [4]), giving rise to the temporal width *σ*_*t*_ = *σ*_*x*_*/v*_0_. It transforms relative to a reference velocity *v*_ref_ for a velocity *v* as *σ*_*t*_*v*_ref_ */v*. Unless stated otherwise, *v* and *v*_ref_ coincided. The time-constants for the BTSP-like plasticity kernel were *τ*_1_ =620 ms, *τ*_2_ =5900 ms, and the scaling for the depressive component was *α* = 0.53. Equation 3 models synaptic weight updates to occur after each lap according to the BTSP-like plasticity rule (see Equation 1), with at most one instruction signal per lap. We evaluated the appearing integrals using left Riemann sums. Instruction timings were either sampled independently or generated through correlated displacements across successive learning epochs. Averaging over repeated simulation this is done over 5 independent realizations with the first 10 laps being discarded. Simulations were conducted with custom python code (version 3.12.13) using `numpy` (version 2.5.4). A comprehensive list of all simulations parameters can be found in Table S2.

The plasticity kernel was constrained by experimental measurements of BTSP-induced changes in hippocampal CA1 pyramidal cells [4]. Parameters were estimated by minimizing the squared error between model predictions (Equation S3) and experimentally measured voltage-ramp changes as a function of pre-BTSP voltage ramp and time difference to the plateau onset. We assumed that at a given location *x* the voltage ramp is a linear function of the synaptic weight established by a pre-synaptic neuron with place field center at *x*:

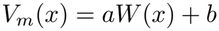

The pre-synaptic neuron has a unit-peak Gaussian place field with *σ*_*x*_ =15 cm. For simplicity, we assumed a uniform traversal speed of 22.5 cm s^*−*1^. Parameter uncertainty was assessed using bootstrap resampling (1000 samples) and a sloppiness analysis [34]. We used `scipy` version 1.18.1 and `jax` version 0.12.0.1 for the fitting and the sloppiness analysis. See Section S1.1 for a complete description of the procedure.

Existence of the stationary equation follows from Vervaat [35], convergence speed can be shown with a coupling argument (Section S1.4, Section S1.6). To ensure that weight updates neither lead to weight divergence nor cause a change in the sign of the weight (thereby violating Dale’s law) the learning rate *ϵ* must obey

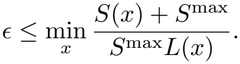

The maximal allowed learning rate in the model thus depends on the time-scales of the plasticity and the traversal as well as reference velocity. The learning rate can be chosen more freely with a bound of *ϵ <* min_*x*_ 2*/L*(*x*) if negative weights are prevented by, for example, clipping.

The central result

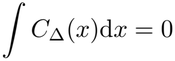

which implies the Mexican-hat like shape of the covariance function under the assumption that instruction signals are uniformly distributed follows from

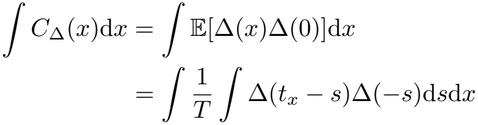

for which, after a change of variables from space to time, we obtain

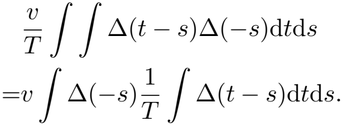

Now

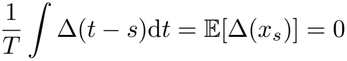

where *x*_*s*_ is the location that is traversed at time *s*, which in turn implies Equation 9. Detailed derivations can be found in Section S1.4–Section S1.11. For the analytical curves displayed above we evaluated all appearing integrals with left Riemann sums. All computations were done with custom python code (version 3.12.13) using `numpy` (version 2.5.4).

During the manuscript preparation, the authors used Claude (Opus 5.5, Anthropic) for copy editing tasks (e.g. identification of grammatical errors, unclear or incorrect formulations) that were subsequently evaluated, and if necessary, corrected by the authors. The same model was used for checking the consistency between the natural language or mathematical description of the study (including parameters) and the computer code generating the numerical results, and for aiding to load the experimental data.

## S1 Supplement

### S1.1 Fitting the Kernel Model to Experimental Data

To obtain biologically plausible parameters for the kernel describing BTSP-like plasticity, we fit the kernel to data from Milstein et al. [4] underlying their Figure 3B. In short, they investigated the change in membrane potential ramp Δ*V*_*m*_ at location *x* due to BTSP as a function of plateau timing and pre-plasticity ramp *V*_*m*_ at location *x*.

We fit a slightly more general kernel to their data:

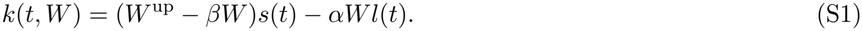

To relate the weight to the membrane ramp we assume a linear relationship between the two. The weight *W* (*x*) established by a CA3 neuron with a place field *x* drives the ramp at location *x* according to the

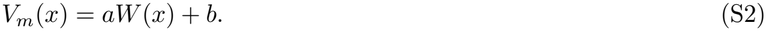

Since for the fitting procedure, the scaling factor can be absorbed into *W* ^up^, we set it in the following to 1. Consequently, we fit

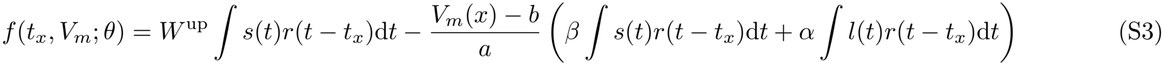

using `scipy.optimize.minimize` with a square error loss to Δ*V*_*m*_(*x*). The fitting procedure thus implicitly assumes a learning rate of *ϵ* = 1. Here, the kernels *s, l* depend on *τ*_1_, *τ*_2_ and the integrals range over a sufficiently large domain to not introduce truncation errors. The traversing velocity is set to 22.5 cm s^*−*1^, and *r* is a unit-peak Gaussian spatial response with standard deviation *σ*(*v*) = *σ*_*x*_*/v* and *σ*_*x*_ =15 cm. The parameters of the models thus are *θ* = (*τ*_1_, *τ*_2_, *b, W* ^up^, *α, β*). See Table S1 for an overview of the parameters.

**Table S1:**
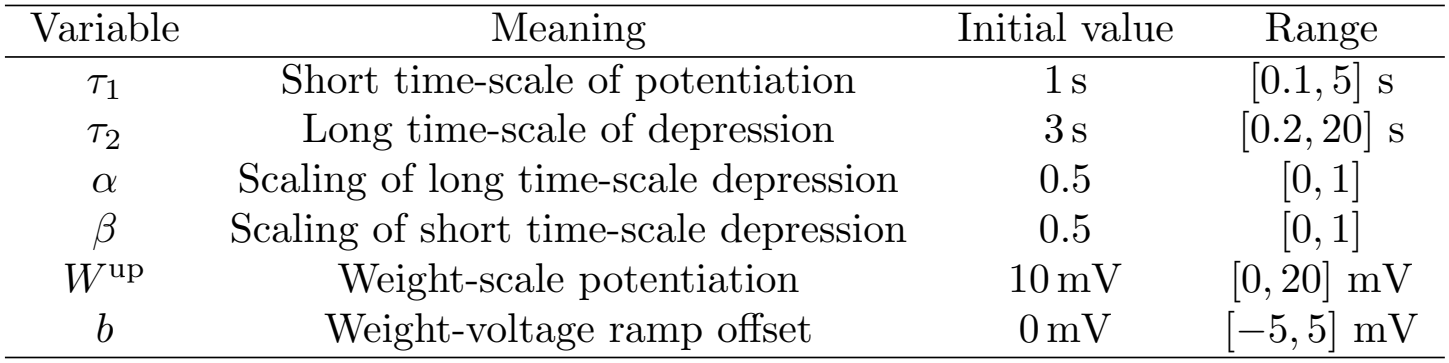
Free parameters in model that is fit to data by Milstein et al. [4].

We discard data that does not have a measurement for all spatial bins on the track. This leads to 38 traces of 100 spatial bins each. To assess the robustness of the fit we perform 1000 bootstrapped fits. For each, we randomly sample 38 traces with replacement to obtain a distribution of fitted parameters (Figure S1.) We observe consistent goodness of fit as well as mostly unimodal parameter distributions implying consistent fitting results. Notably, for most fits, *β* is close to zero (the left boundary of the interval the parameter is allowed to vary in). Additionally, *τ*_2_ reaches the right boundary for some fits. Taking the optimal fit and systematically varying only *τ*_2_ reveals that, after a specific value of *τ*_2_ is reached, increasing it only slightly worsens the goodness of fit *R*^2^. This suggests that for *τ*_2_ the optimization yields a lower bound instead of a truly optimal parameter.

To further investigate the issue we perform a sloppiness analysis [34] (Figure S2). For this (and for the remainder of the fitting procedure) we consider a reduced model where we set *β* = 0, thus eliminating this free parameter from the fit. The analysis reveals that the smallest eigenvalue of Hessian matrix of the loss at the optimal parameters is approximately one order of magnitude smaller than the next eigenvalue. The corresponding eigenvector is dominated by contributions from parameter *τ*_2_, implying that indeed this parameter is only loosely constrained by the data. This can be explained by the data itself. Milstein et al. [4] used a track of 187 cm length.

For the subsequent analyses and simulations, we used the kernel parameters obtained from fitting the full dataset to the reduced model. Comparing the recorded data by Milstein et al. [4] with the fit traces at the optimal parameters reveals nonetheless good qualitative agreement (Figure 2). The parameters entering the model are *τ*_1_ = 0.62 s, *τ*_2_ = 5.9 s, *α* = 0.53, where we normalized weight scale to *W* ^up^ = 1. Note that *τ*_2_ attains a physiologically plausible value. The complete parameter set is summarized in Table S2.

Note that for positive *b* (as is the case for most fits) the weight dependent depression of the model is extended by a wide *l* dependent potentiation to fit the data. This potentiation acts as an offset for small initial ramps, and is suppressed for large initial ramps. Consequently, it has a limited effect on the kernel estimation that aims to capture depressive effects for large initial ramps (initial ramps are between [−1.24 mV, 13.09 mV] with 0.0., 0.3, and 3.2 being the first, second and third quartile, the optimal estimated *b* for the reduced model is 1.91). For example, fitting a further model for which *b* = 0 to traces with initial ramps that are greater than 2.5 mV leads to *τ*_1_ =0.8 s, *τ*_2_ =5.2 s, and *α* = 0.46.

**Figure S1:**
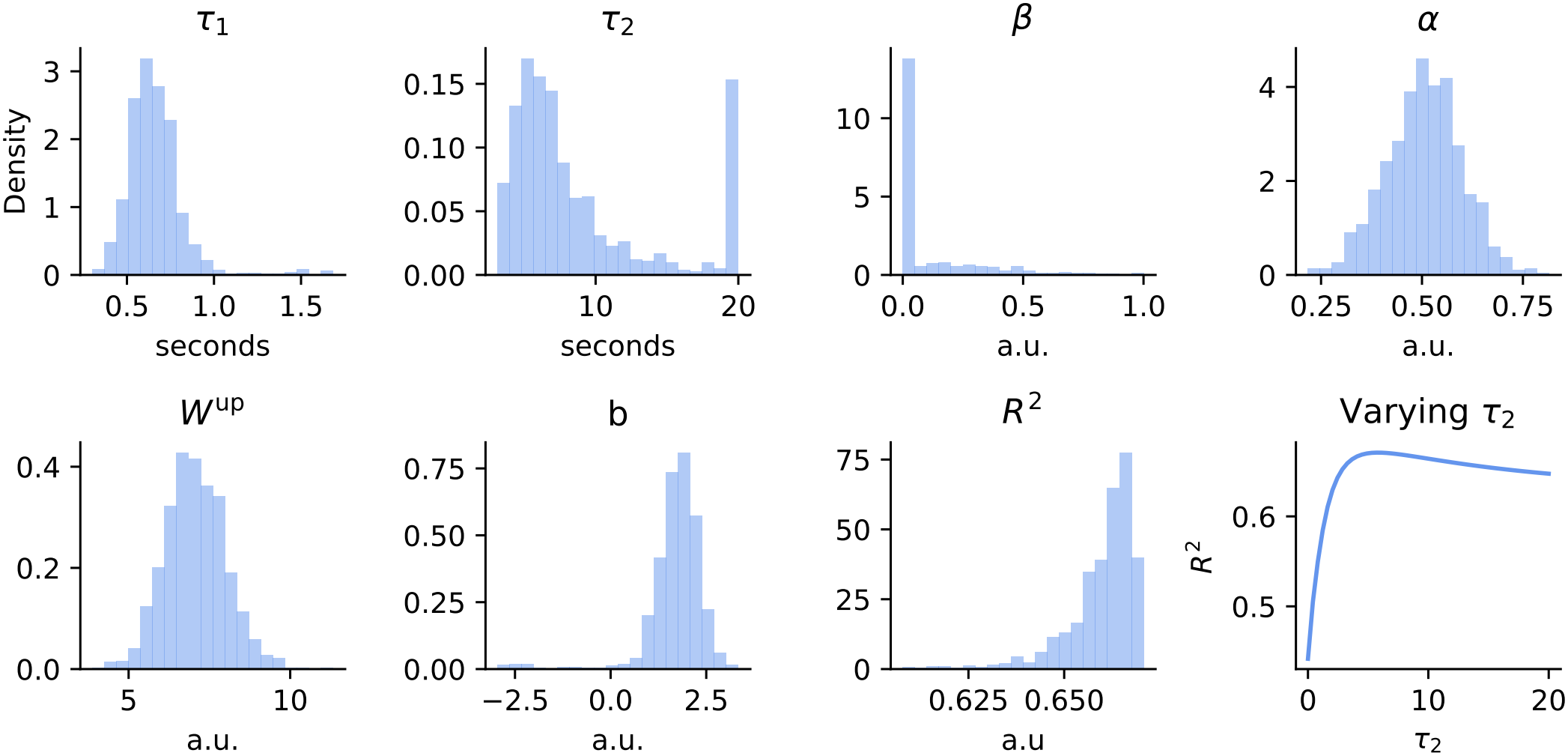
Distribution of fit parameters and R^2^ across 1000 repetitions of fitting procedure for the full model.

**Figure S2:**
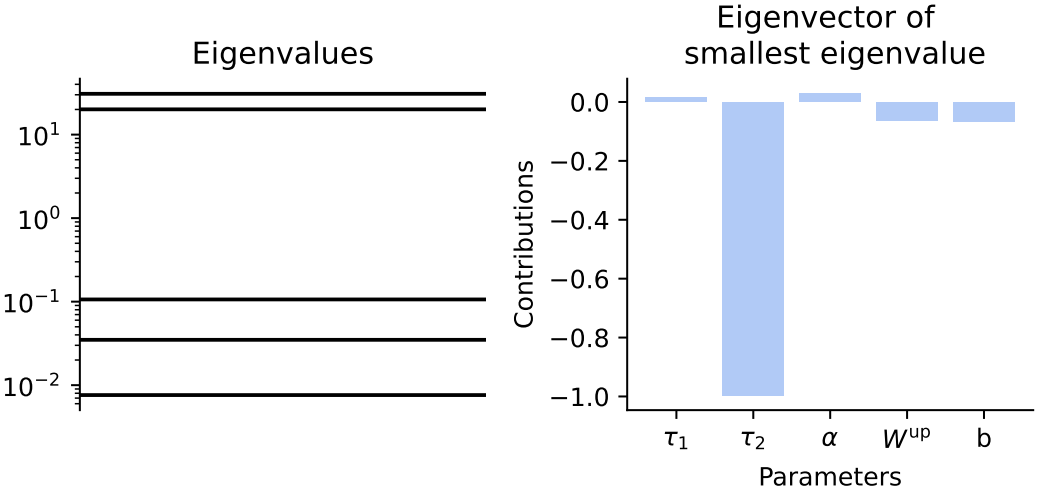
**Left** Eigenvalues of Hessian matrix of loss with respect to parameters at optimal parameters. **Right** Eigenvector entries of the smallest eigenvalue.

### S1.2 Model Parameters

**Table S2:**
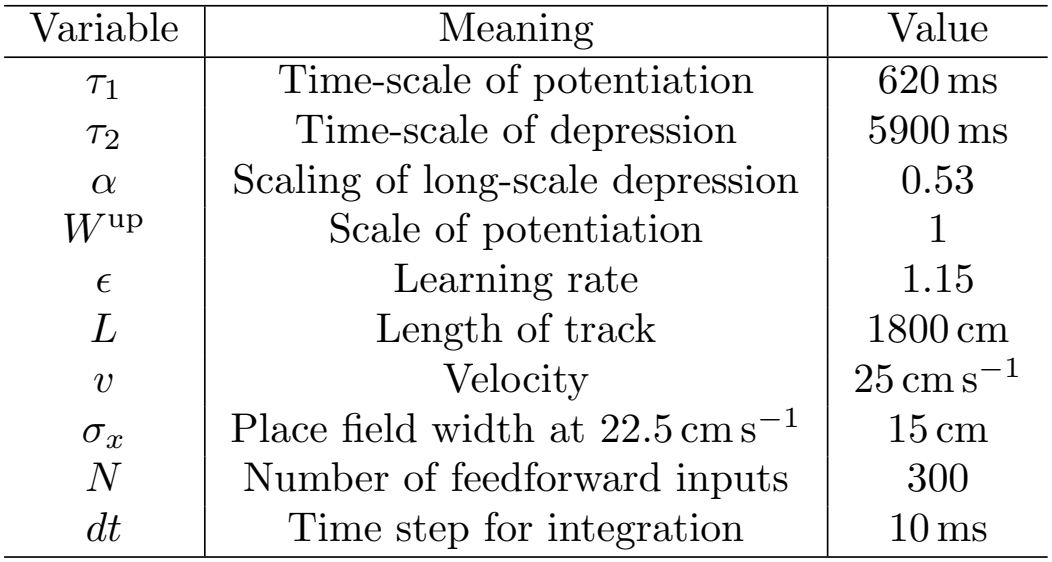
Model parameters.

| Variable | Meaning | Value |
|---|---|---|
| *τ*<sub>1</sub> | Time-scale of potentiation | 620 ms |
| *τ*<sub>2</sub> | Time-scale of depression | 5900 ms |
| *α* | Scaling of long-scale depression | 0.53 |
| *W*<sup>up</sup> | Scale of potentiation | 1 |
| *ϵ* | Learning rate | 1.15 |
| *L* | Length of track | 1800 cm |
| *v* | Velocity | 25 cm s<sup>−1</sup> |
| *σ*<sub>*x*</sub> | Place field width at 22.5 cm s<sup>−1</sup> | 15 cm |
| *N* | Number of feedforward inputs | 300 |
| *dt* | Time step for integration | 10 ms |

### S1.3 Constraints on the Learning Rate

For the equation

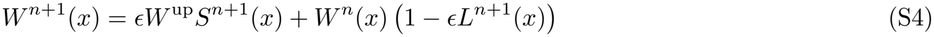

to make sense physiologically the weights are neither allowed to grow without bounds nor are they allowed to flip the signs (Dale’s law, asserting that excitatory synapses cannot become inhibitory). The first condition can be met by ensuring |1 − *ϵL*^*n*+1^(*x*)| *<* 1 which is satisfied if *ϵ <* 2*/L*^max^ where *L*^max^ is the maximal value that can be attained by *L*(*x*) (i.e. when the instruction signal is perfectly aligned to the input).

For the second condition it suffices to consider largest attainable weight since the transformation is affine and 0 is mapped to *ϵW* ^up^*S*(*x*) ≥ 0. Two cases can occur: An overshoot after the first plasticity event after which the weight relaxes to the mean (relaxation-case, note that we here already can assume convergence due to the first bound on the learning rate). In this case, the maximum weight is attained after the weight is 0 and reads as *ϵW* ^up^*S*^max^. Secondly, convergence to the maximum from below through repeated identically located instruction signals (non-relaxation case). In this case the maximum is the mean and obeys

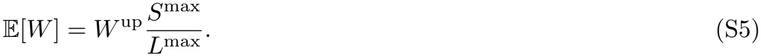

Thus the maximum weight is 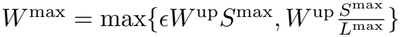.

The first case leads to

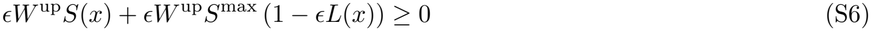

which implies

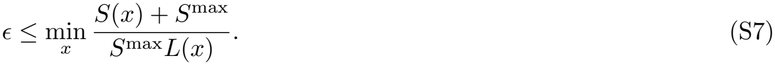

Since the relaxation case can only occur if 1 − *ϵL*(*x*) *<* 0 this implies for the non-relaxation case *ϵ* ≤ 1*/L*^max^. But

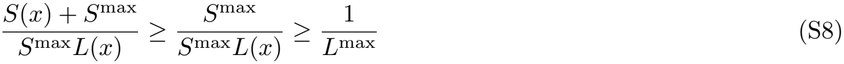

shows that Equation S7 already includes the non-relaxation case, showing that this is the bound for preventing sign changes of the weight.

Since (*S*(*x*) + *S*^max^)*/S*^max^ ≤ 2 a learning rate that satisfy Equation S7 automatically prevents weight divergence as

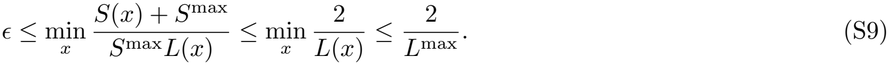

Note that the maximally allowed learning rate also depends on the velocity and reference velocity through *S*(*x*), *L*(*x*).

Maximal learning rates for various velocities and reference velocities are displayed in Table S3

**Table S3:** Maximal Learning Rates Bound on learning rate according to Equation S7 for various v and v_ref_.

| *v*<sub>ref</sub><br>*v* | 15 cm s<sup>−1</sup> | 20 cm s<sup>−1</sup> | 30 cm s<sup>−1</sup> | 40 cm s<sup>−1</sup> |
|---|---|---|---|---|
| 12.5 cm s<sup>−1</sup> | 1.5 | 1.2 | 0.9 | 0.8 |
| 18.5 cm s<sup>−1</sup> | 2.1 | 1.6 | 1.2 | 1.0 |
| 24.5 cm s<sup>−1</sup> | 2.7 | 2.1 | 1.5 | 1.2 |
| 30.5 cm s<sup>−1</sup> | 3.3 | 2.5 | 1.8 | 1.4 |
| 36.5 cm s<sup>−1</sup> | 4.0 | 3.0 | 2.1 | 1.6 |
| 42.5 cm s<sup>−1</sup> | 4.6 | 3.5 | 2.4 | 1.8 |
| 48.5 cm s<sup>−1</sup> | 5.2 | 3.9 | 2.7 | 2.1 |
| 54.5 cm s<sup>−1</sup> | 5.8 | 4.4 | 3.0 | 2.3 |
| 60.5 cm s<sup>−1</sup> | 6.5 | 4.9 | 3.3 | 2.5 |
| 66.5 cm s<sup>−1</sup> | 7.1 | 5.4 | 3.6 | 2.8 |
| 72.5 cm s<sup>−1</sup> | 7.7 | 5.8 | 3.9 | 3.0 |

### S1.4 Convergence to the Stationary Distribution

Stochastic processes of the form

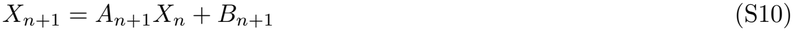

where (*A*_*n*+1_, *B*_*n*+1_) are assumed to be i.i.d and independent of *X*_*n*_ are sometimes referred to as “Kesten processes” due to their pioneering treatment in Kesten [36]. The one-dimensional case relevant here allows for a different convergence condition that is used here ([35]).

Under the independence assumptions stated in the main text, the affine recurrence relation

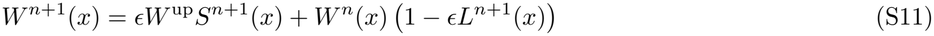

converges in distribution if

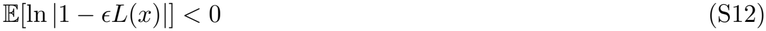

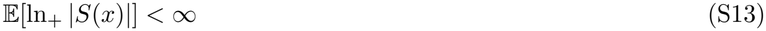

where ln_+_ *x* = max(0, ln *x*). The first condition ensures that the recurrence retracts while the second one controls that the additive terms does not grow too fast. The first condition is met by our assumption for *ϵ*, the second one follows from *S*(*x*) being bounded. Thus, the recurrence relation converges to a unique stationary distribution.

The limiting distribution is only independent of the initial conditions for given *x* if *L*^*n*^(*x*) *>* 0 infinitely often. Since (*S*^*n*^, *L*^*n*^) are assumed to be i.i.d, we have either *L*^*n*^(*x*) *>* 0 infinitely often or *L*^*n*^(*x*) = *S*^*n*^(*x*) = 0 for all *n*. In the first case, the limiting distribution satisfies

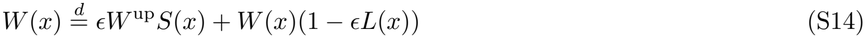

where (*S*(*x*), *L*(*x*)) ~ (*S*^*n*^(*x*), *L*^*n*^(*x*)) and independent of *W* (*x*). In the second case, the initial value never changes, making the expression valid if interpreted for the initial conditions. Thus, the equation is true unconditionally, if the limiting *W* is set to the initial condition for those *x* with *L*^*n*^(*x*) = *S*^*n*^(*x*) = 0 for all *n*.

**Figure S3:**
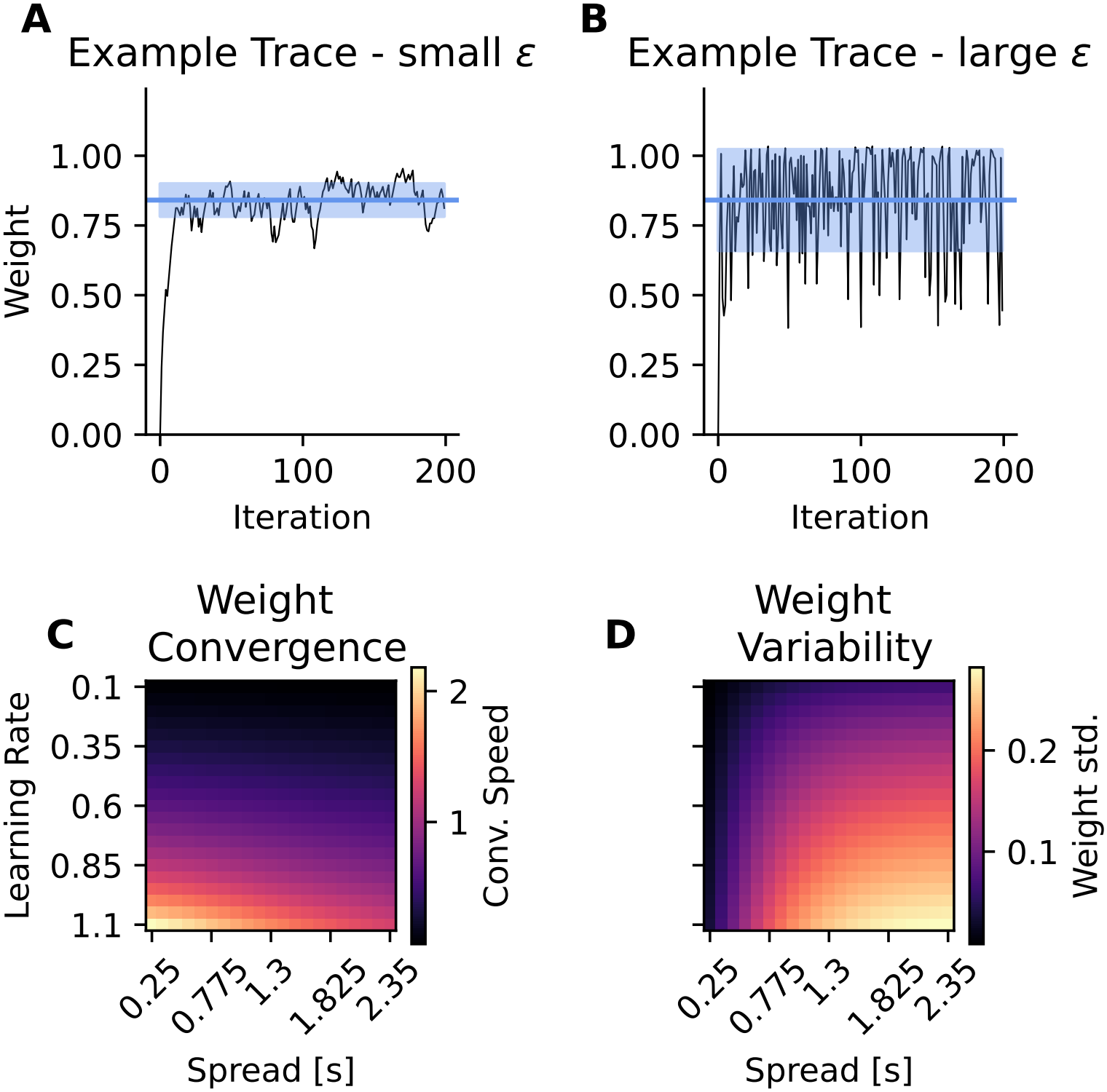
Weight evolution, convergence, and instruction timing dependence. **A** Example weight evolution of the single synapses *W* (*L/*2) (black curve) for small learning rate (*ϵ* = 0.2). Theoretical prediction of mean and variance in blue. For a large learning rate characteristic for BTSP the convergence is fast, but at the same time the weight fluctuates strongly. Instruction timings are sampled from a normal distribution with mean around *L/*2*/v* and standard deviation of 0.75 s. **B** As in A but for large learning rate (*ϵ* = 1.15). **C** Convergence speed of weights assessed by *−* log E[|1 *− ϵL*(*x*)|] as a function of learning rate and spread. **D** Weight variability as a function of spread and learning rate. For high learning rates, precise instruction timings (small *l*) can drastically reduce weight variability.

### S1.5 Stationary Mean and Variance

We start from the stationary solution of the recurrence equation

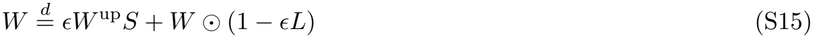

that holds true in distribution and for which *W* is independent of (*S, L*). In the following we often drop “in distribution” for convenience. Taking the expectation yields

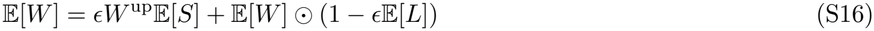

where we used independence of *W* from (*S, L*). This immediately implies

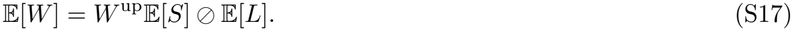

For the product of two weights from the stationary distribution we obtain

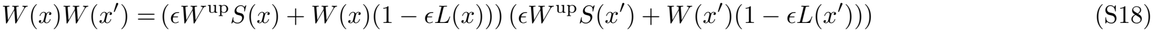

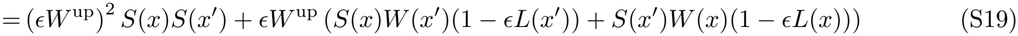

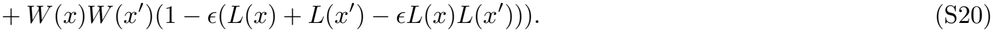

Taking the expectation and subtracting the last term yields

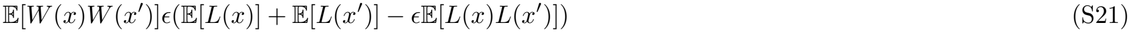

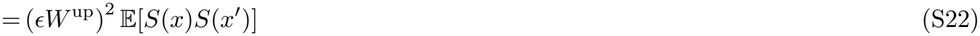

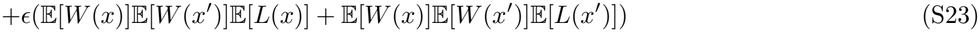

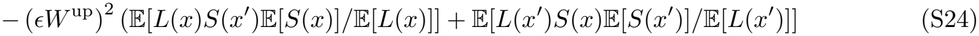

where we repeatedly used E[*W* (*x*)] = *W* ^up^E[*S*(*x*)]*/*E[*L*(*x*)]. A direct verification now shows that

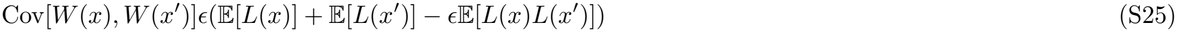

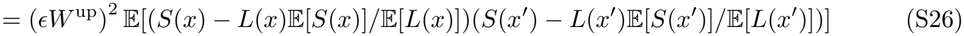

implying

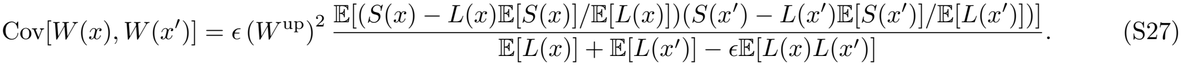

Writing

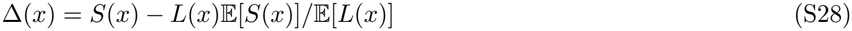

for the weighted competition between the potentiation overlap *S*(*x*) and the depression overlap *L*(*x*), we first note that E[Δ(*x*)] = 0 and that

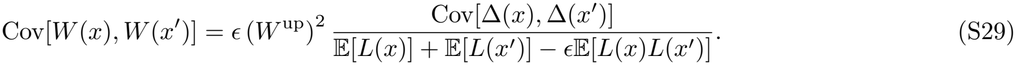

Since by assumption *ϵL*(*x*) ∈ [0, 2) for all *x* it holds that *ϵ*^2^*L*(*x*)*L*(*x*′) *< L*(*x*) + *L*(*x*′), implying that the denominator of the covariance is always positive if E[*L*(*y*)] *>* 0 for at least one *y* = *x, x*′.

### S1.6 Convergence Speed to Stationary Distribution

Let *W*_0_, 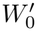 be two initial conditions for the affine recurrence relation Equation 3 that converge to stationary distribution with the same law. We denote the *n* + 1-st iteration of the recurrence relation given an identical realization of (*S*^*i*^, *L*^*i*^) but the aforementioned potentially different initial conditions by *W* ^*n*+1^ and *W* ^*n*+1*′*^ respectively. By a standard bound for the 1-st Wasserstein distance *W*_1_ we have

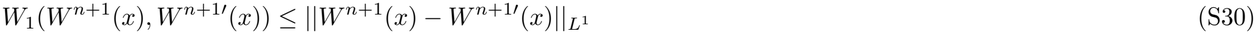

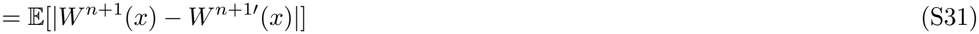

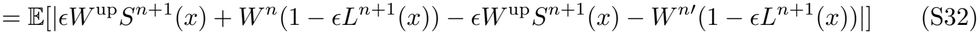

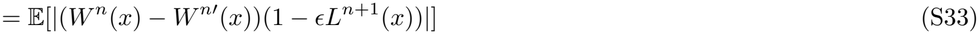

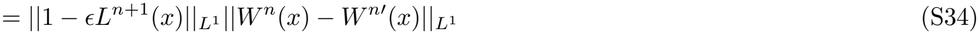

where for the last step we used independence. Repeating the procedure then yields

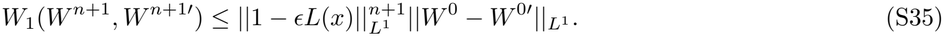

Choosing as *W* ^0*′*^ the stationary distribution *W* and noting that this distribution remains invariant under the recurrence relation, we conclude

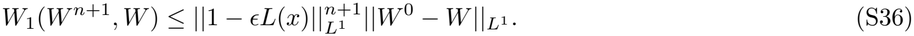

### S1.7 Uniform Plateau Onset - Stationary Covariance Function

In the following, we assume uniform plateau probability for the time that is required to completely traverse the track. For a given instruction signal at time *t*_*∗*_ we calculate

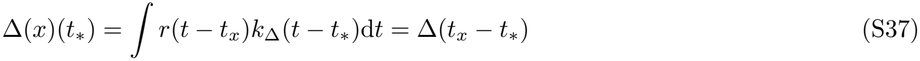

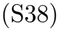

where

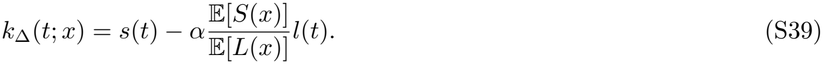

Δ(*x*)(*t*_*∗*_) does not depend on the concrete choice of *x* since

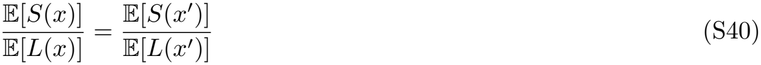

for all *x, x*′ since the instruction timings are uniformly distributed. Thus *k*_Δ_(*t*; *x*) = *k*_Δ_(*t*; *x*′) = *k*_Δ_(*t*) This implies

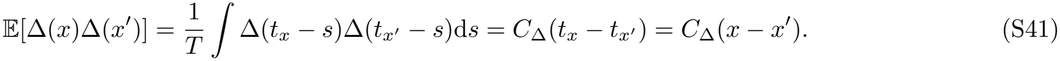

Additionally we conclude that

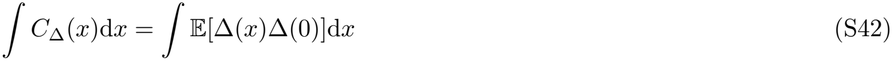

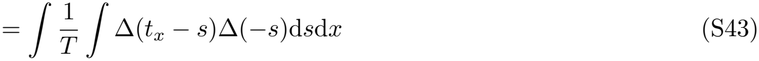

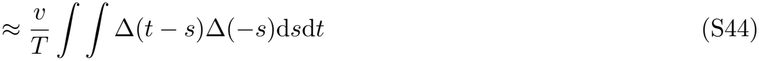

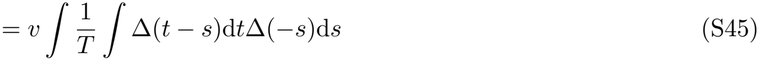

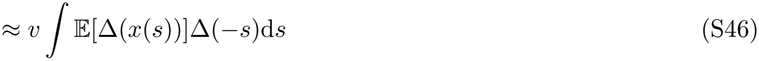

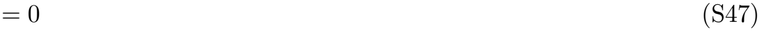

where we changed variables between space and time and assumed that place field centers are sufficiently dense.

### S1.8 Non-uniform plateau onset - Stationary Covariance Function

If the instruction timing is not assumed to be uniformly distributed along the track, the integral kernel that determines Δ(*x*)(*t*_*∗*_) depends, in general, on the cell identity. We thus need to take the density of instruction signals *ρ*(*t*) specifically into account for the covariance:

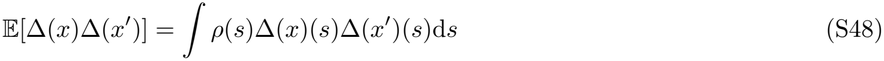

In the special case studied here we are interested in the covariance of weights *W* (*x*), *W* (*x*′) with instruction timing density 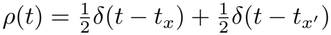. This condition implies

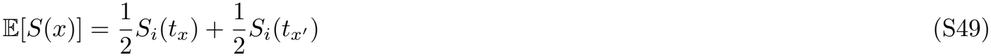

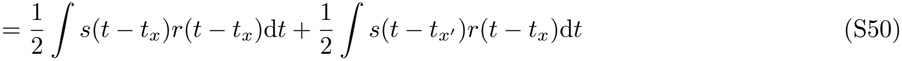

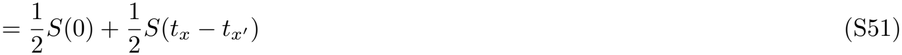

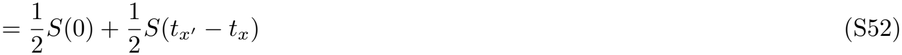

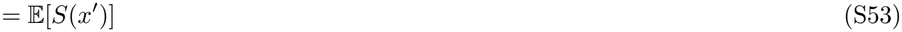

and similarly E[*L*(*x*)] = E[*L*(*x*′)], which in turn again gives *k*_Δ_(*t*; *x*) = *k*_Δ_(*t*; *x*′) = *k*_Δ_(*t*). Writing

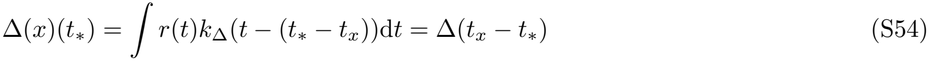

we conclude that

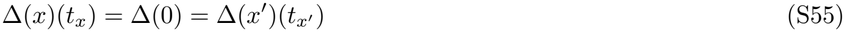

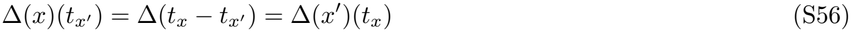

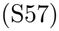

Thus, the covariance reduces to

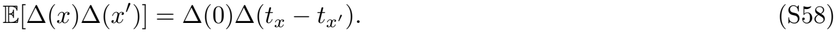

and since

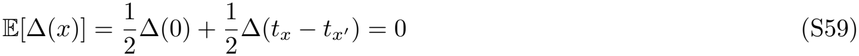

we obtain

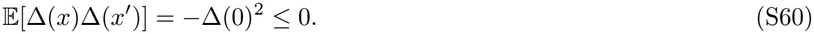

Writing *d* = *t*_*x*_ − *t*_*x*_′

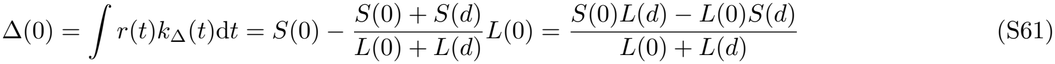

which yields

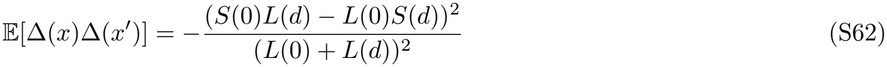

Using the same notation we conclude that

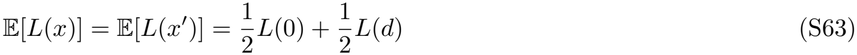

and finally calculate

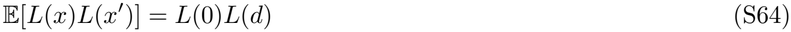

from which we conclude

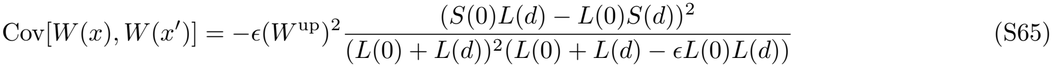

### S1.9 Non-uniform plateau onset - Average Minimum

To assess the zone in which synaptic competition suppresses weights of previously induced representations we consider

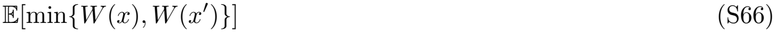

under the same assumptions regarding the instruction timing as in the previous Section S1.8. We assume that *W* (*x*) ≥ *W* (*x*′) if the last instruction occurred at *t*_*x*_. This assumption is justified if the learning rate is assumed to be large. Assuming that the weights are at equilibrium, and using again the notation 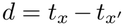 as well as exploiting the symmetry induced by the timing densities timing density 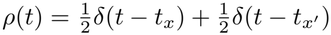, we conclude

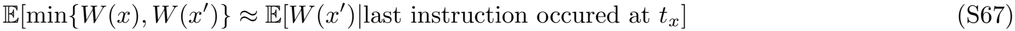

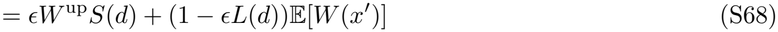

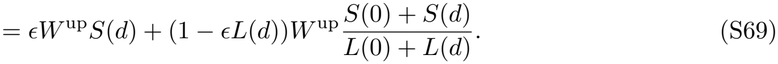

See Figure S4 for a comparison between Equation S69 and simulation data.

**Figure S4:**
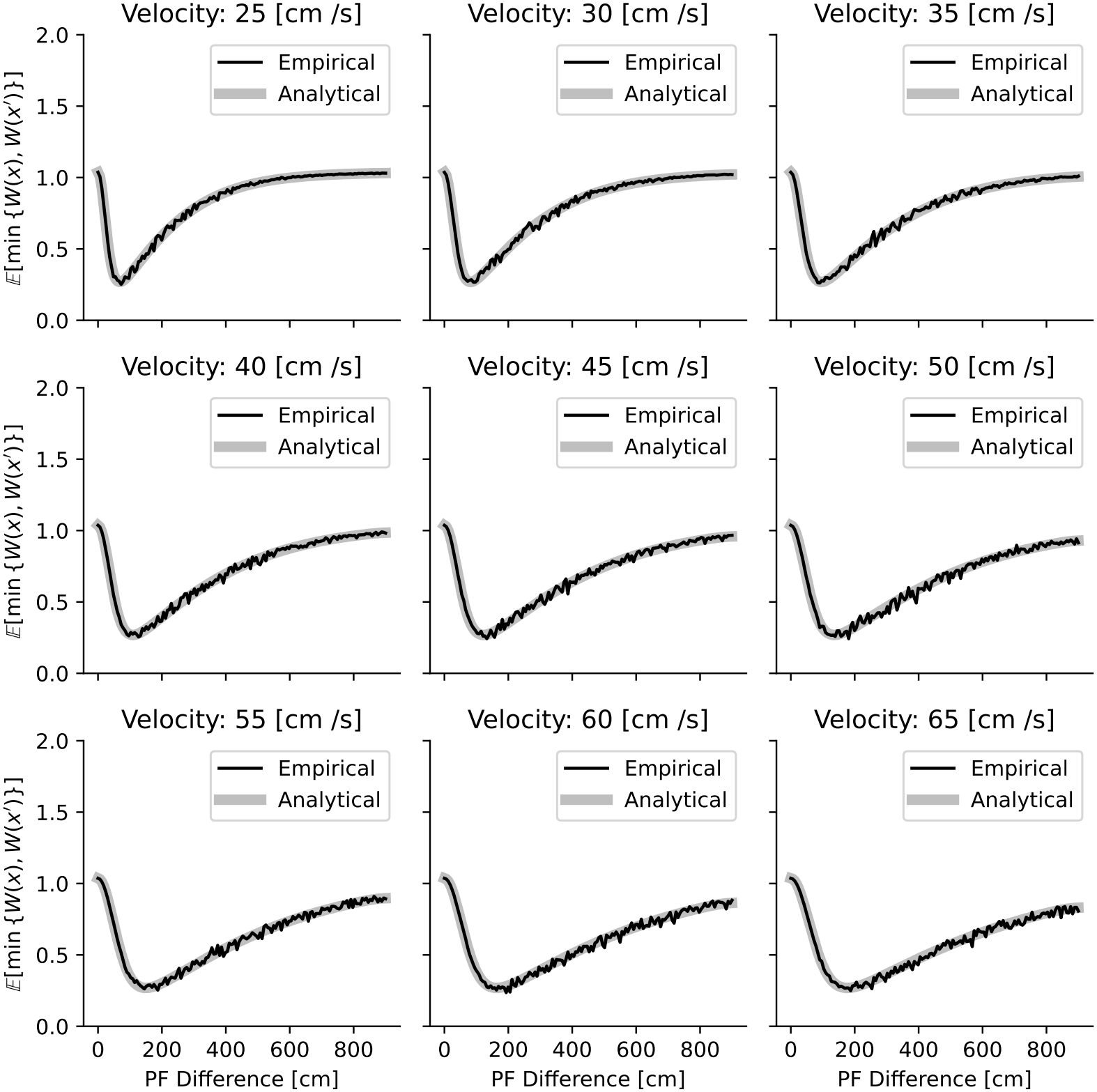
**Expected minimum weight of** *W* (*x*) **and** *W* (*x*′) Analytical curves are given by Equation S69, empirical curves are averaged over 5 random seeds.

**Figure S5:**
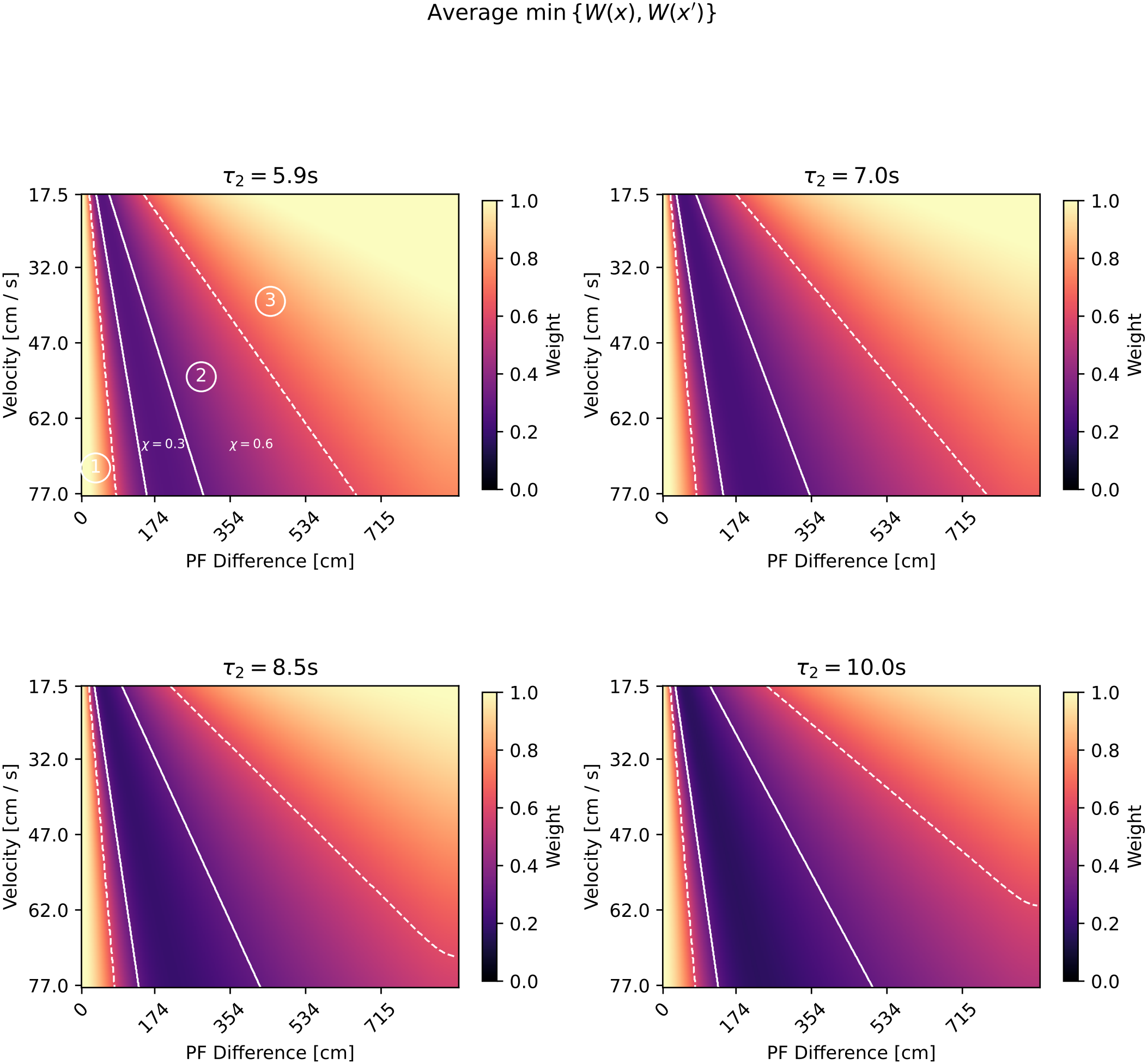
The three memory regimes as in Figure 6 for varying *τ*_2_. Level-set enclose areas of phase space for which E[min*{W* (*x*), *W* (*x*′)*}*] *≤ χ ·* E[*W* (*x*)|*d* = 0].

**Figure S6:**
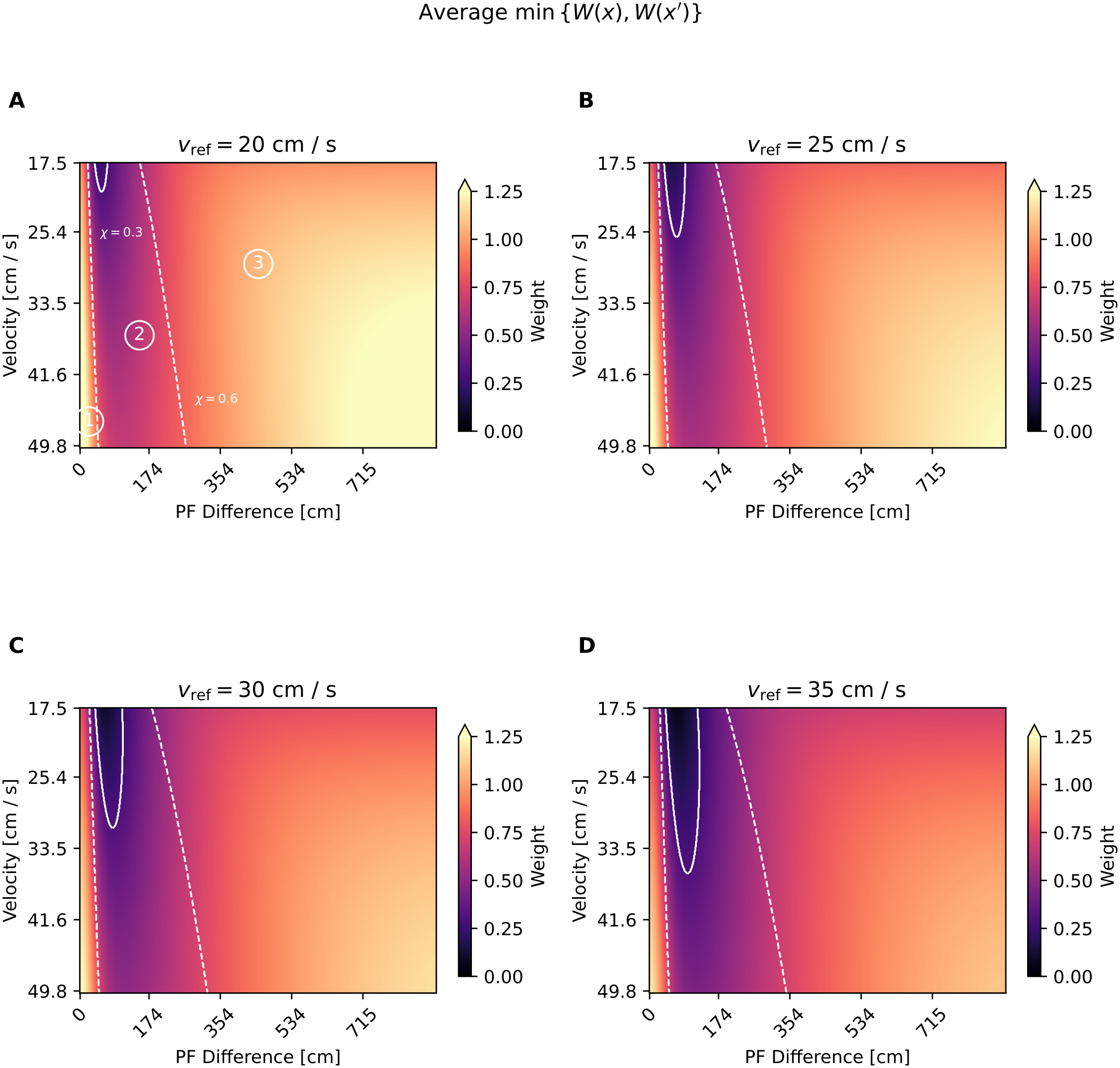
As for Figure S5 but for fixed reference velocity per plot. Results here used *ϵ* = 1.05.

**Figure S7:**
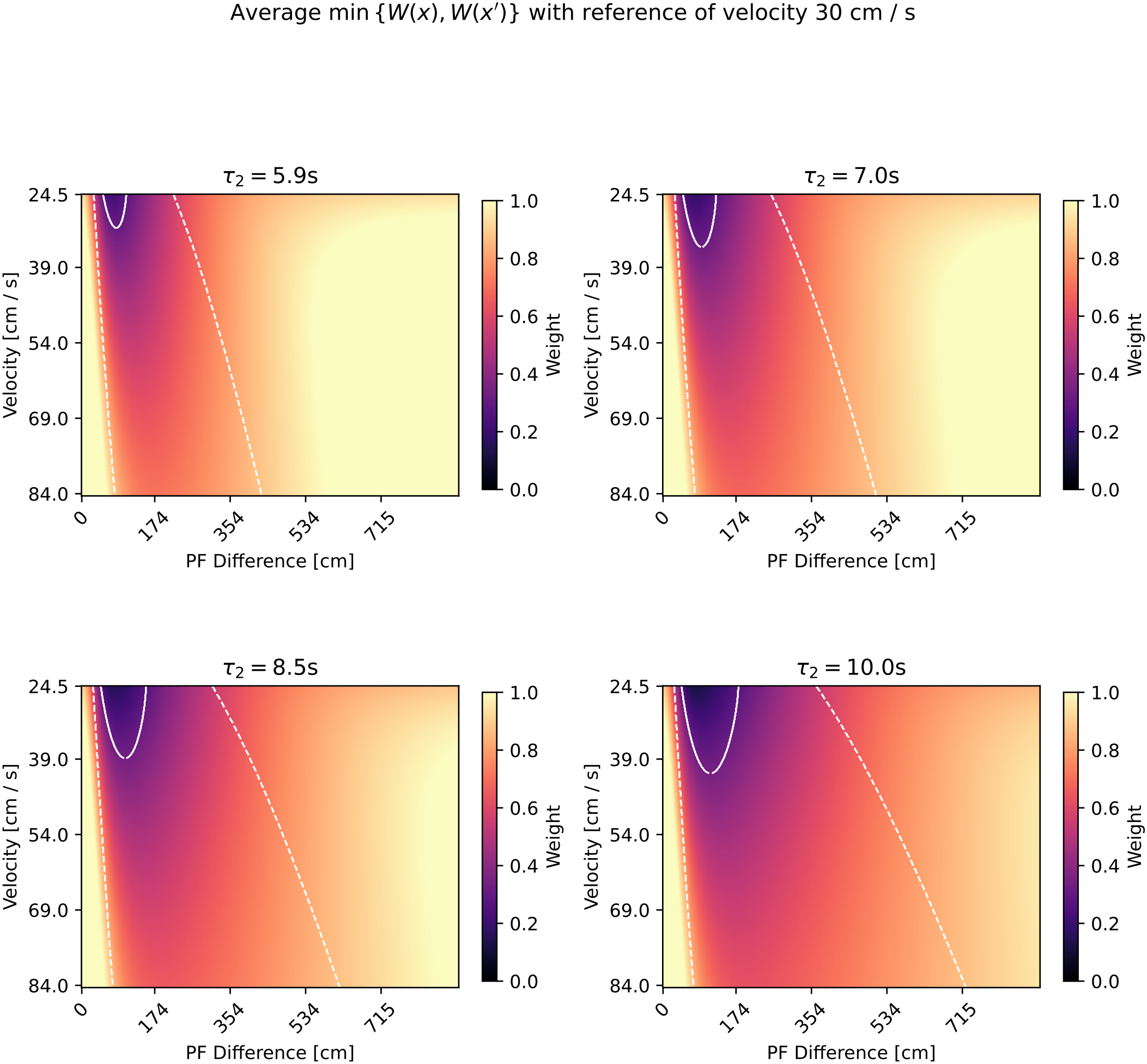
As for Figure S5 but for globally fixed reference velocity of *v*_ref_ =30 cm s^*−*1^ and varying *τ*_2_. Results here used *ϵ* = 1.05.

### S1.10 Biased Instruction Signal Timing

Up to this point we assumed (*S*^*n*^, *L*^*n*^) to be independent. This condition critically depends on the (implicit) instruction timing 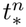. If these are independent for *n*, so are (*S*^*n*^, *L*^*n*^). In the following we relax the independent assumption requiring 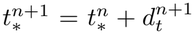 for some random variable *d*_*t*_. To carry out the mathematical analysis, we assume that instruction signals occur when the agent is located precisely at a place field center. We thus change coordinates from time to space and write for the instruction locations *x*_*n*+1_ and *d* for the increment.

In general, these assumptions do not lead to a stationary weight distribution. This can for example be seen by assuming that *d* is a deterministic step. In this case, we expect a “traveling wave” in the weight space.

To obtain a quantity that is stationary we define an instruction centered coordinate system for the weights: *U* ^*n*^(*x*) = *W* ^*n*^(*x* + *x*_*n*_) and similarly for *L* and *S*. Then

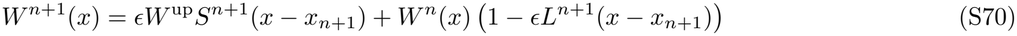

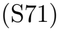

which implies

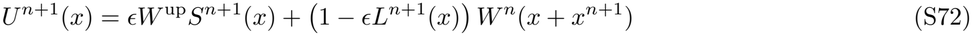

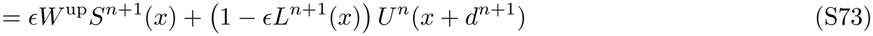

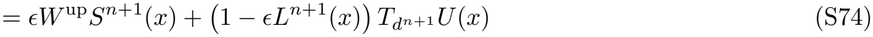

where *T*_*d*_*U*(*x*) = *U*(*x* + *d*) is the shift operator and *d*^*n*+1^ = *x*^*n*+1^ − *x*^*n*^. Under the above assumption on the learning rate, Equation S74 converges in distribution to a solution *U*(*x*) which satisfies

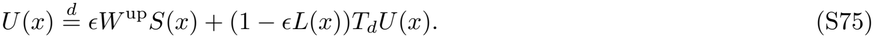

Here *d* is independent of *U*. For the mean centered weight this implies

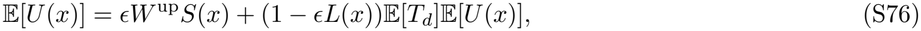

which can be solved with a fixed-point iteration.

We considered three distributions of instruction displacements, with mean shifts corresponding to the merging, overwriting, and coexistence regimes identified in the phase diagram (Figure S8). When successive instructions are centered at small displacements, their effects overlap, producing gradual representational drift in the direction of the imposed shift (Figure S8 A, B). When the mean displacement falls within the exclusion zone, suppression of previously established representations produces abrupt relocations rather than gradual drift (Figure S8 C, D). This behavior resembles the place-field translocations associated with bidirectional BTSP [4]. Finally, sufficiently large displacements allow previously established representations to persist alongside newly formed ones, resulting in the coexistence of multiple fields (Figure S8 E, F).

**Figure S8:**
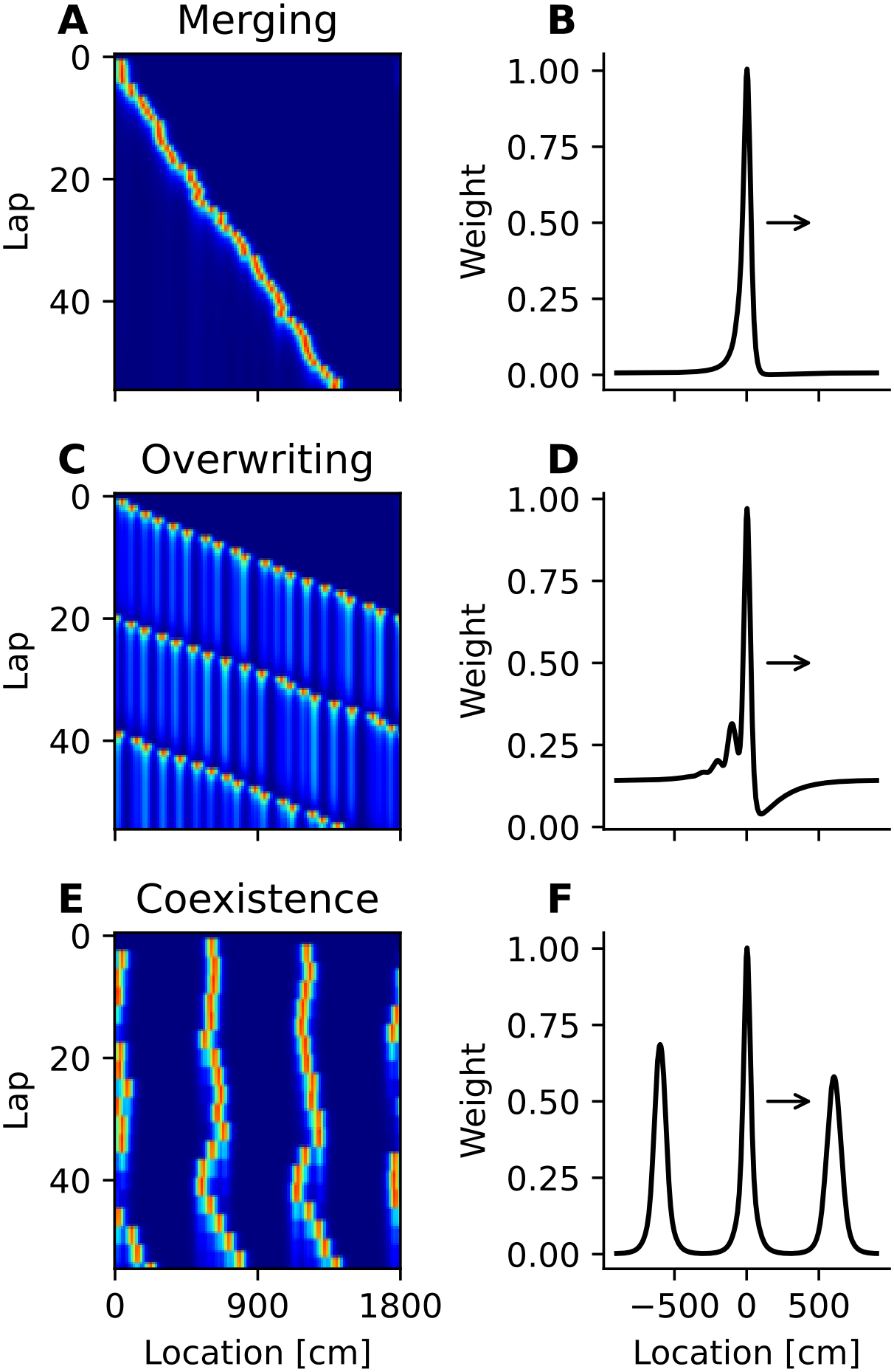
Biased instruction signals govern weight evolution, For the fixed point iteration *d* is drawn from a Gaussian distribution restricted to the grid of input place field locations with mean *m* and standard deviation *σ* =42 cm where the maximally allowed distance from the mean is *σ*. For the direct simulation of the weight evolution *d* is drawn from a Gaussian distribution with mean *m/v* and standard deviation *σ/v* where again the range from which the shift can be sampled is restricted. In contrast to the sampling for the fixed point iteration the shifts are not restricted to the place field locations. Arrows indicate direction of movement. **A, B** Weight evolution and expected centered weight with mean shift *m* =24 cm is located in merging domain. **C, D** As for **A, B** but with mean shift of 90 cm located in overwriting domain. **E, F** As for **A, B** but with mean shift of 600 cm located in coexistence domain.

### S1.11 Cortical BTSP

For cortical network the inputs to a given neuron can no longer be assumed to be organized in such an orderly fashion as is the case for CA3 inputs. In particular, cortical input neurons *i* cannot be indexed by a smooth variable parameterizing representational space. Additionally, usually each input neuron has more than one receptive field. Assuming uniform instruction signal onsets we again consider

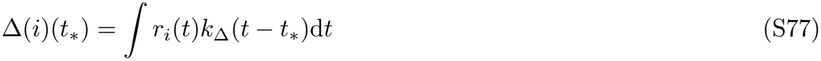

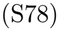

where *i* denotes a pre-synaptic neuron and the time-integral parametrizes a (periodic) trajectory to representational space where the neuron can be active at various points in time. Again,

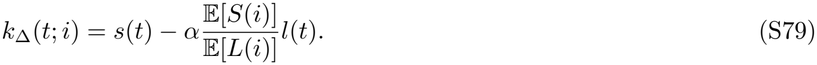

where under the assumption of uniformity *k*_Δ_ is independent of *i*.

We calculate

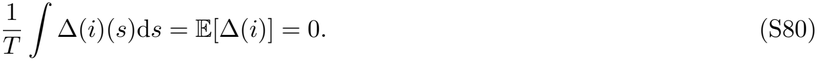

which in turn implies

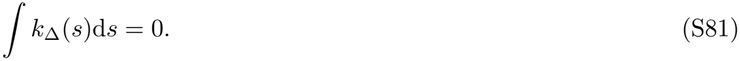

Similarly

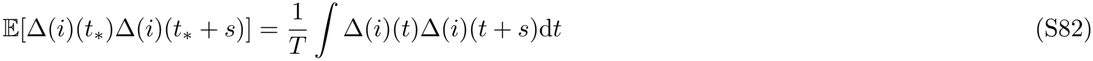

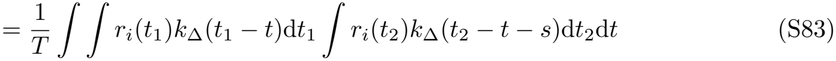

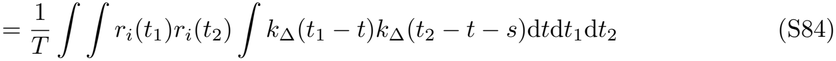

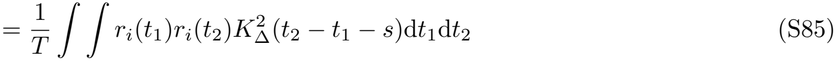

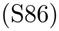

Averaging over noise realization of the input and assuming its stationary, we obtain

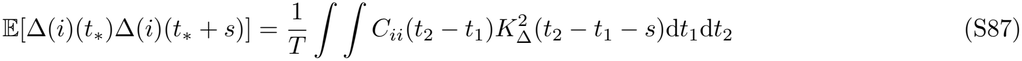

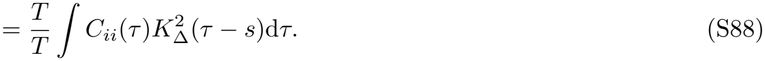

Now a direct computation shows

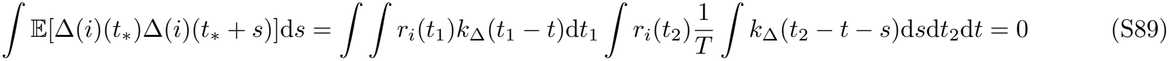

from which we conclude

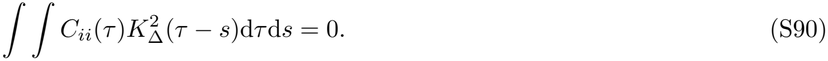

Since *r*_*i*_ is positive so is *C*_*ii*_(*τ*) for all *τ* and thus

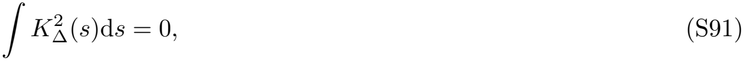

i.e. 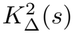 must be negative for intermediate values of *s* since 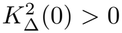and 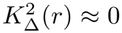 for large 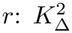 is again suggested to have an approximately Mexican-hat shape.

A similar calculation additionally yields

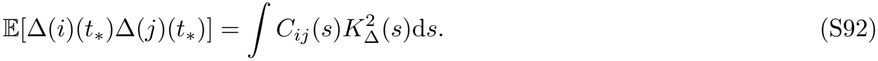

**Figure S9:**
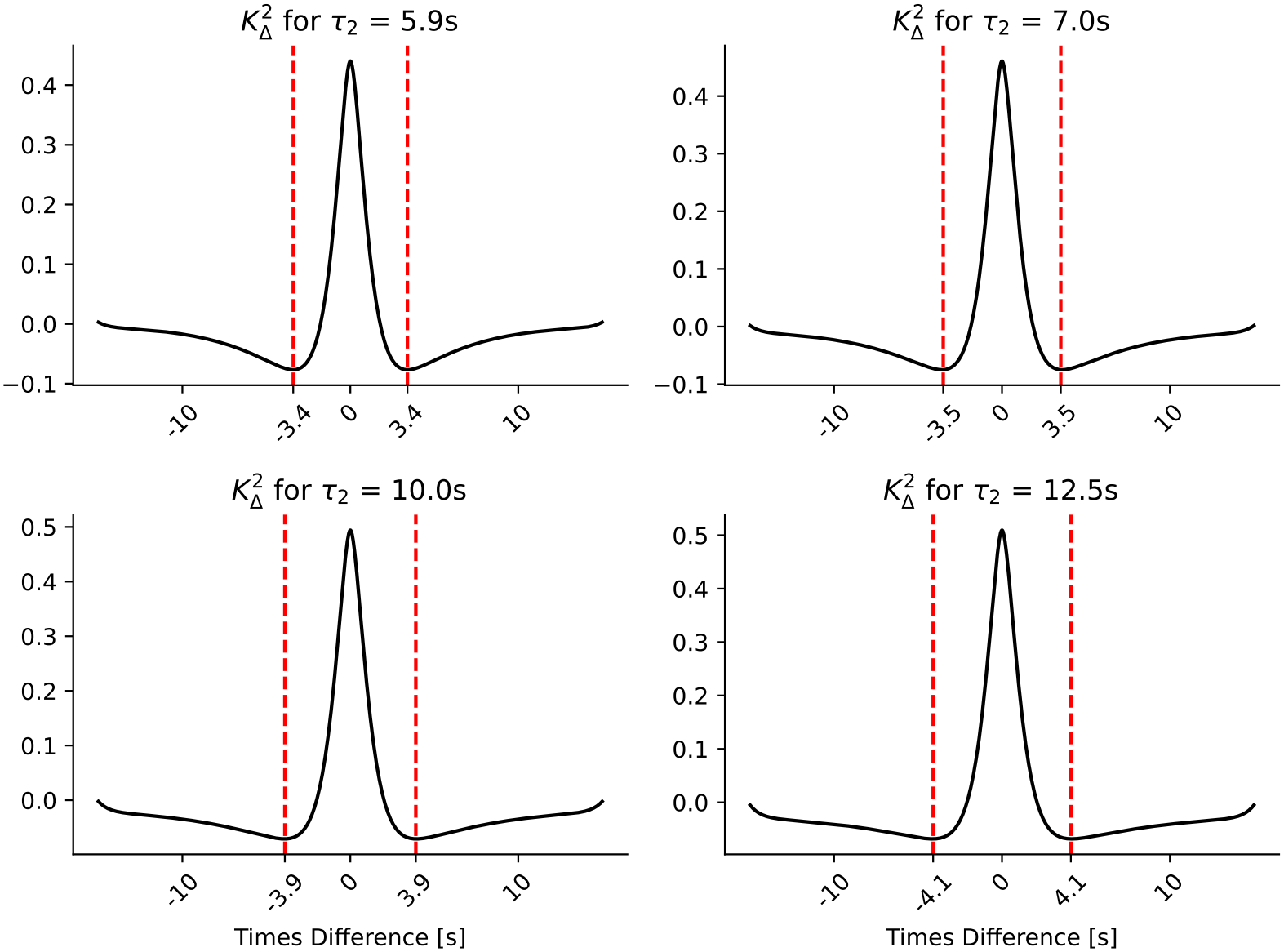
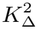 for parameters of the plasticity kernel as in Table S2 except for *τ*_2_ which is varied across the panels. Red vertical lines indicate the minima of 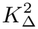. For each *τ*_2_, the factor E[*S*]*/*E[*L*] is evaluated directly via 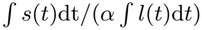.

